# Myeloid HIF1α Orchestrates Immunometabolic Reprogramming and Promotes Peripheral Nerve Regeneration

**DOI:** 10.64898/2026.12.09.772699

**Authors:** Mitre Athaiya, Damien Sutton, Hannah J. Hafner, Ligia B. Schmitd, Na Li, Meghan Tuttle, Xiao-Feng Zhao, Sarah N. Steiner, Peter Sajjakulnukit, Matthew C. Finneran, Evan Chung, Craig N. Johnson, Riki Kawaguchi, Ruth M. Stassart, Daniel H. Geschwind, Costas A. Lyssiotis, Roman J. Giger

## Abstract

Peripheral nerve injury elicits a rapid innate immune response, but how myeloid cells shape the injured nerve niche remains incompletely understood. Here we show that myeloid-specific *Hif1a* deletion does not substantially alter immune cell accumulation in injured nerves, yet delays sensory and motor axon regeneration, target reinnervation, and functional recovery following sciatic nerve injury. Single-cell transcriptomics reveal altered metabolic gene expression in myeloid cells and upregulation of oxidative phosphorylation-associated gene programs in stromal cells and Schwann cells. In the injured nerve, *Hif1a* supports glycolytic gene expression and expression of the macrophage markers ARG1 and CD206. In primary macrophages, extracellular flux analysis and targeted metabolomics show that *Hif1a* deficiency blunts lipopolysaccharide-induced glycolysis and TCA-cycle remodeling, preserves mitochondrial respiration, reduces extracellular lactate accumulation, and impairs delayed ARG1 induction. Myeloid-specific deletion of the HIF1α transcriptional target, lactate dehydrogenase A (*Ldha*), reduces ARG1 expression and produces a modest axon regeneration defect, suggesting that additional HIF1α-dependent mechanisms contribute to repair. Finally, pharmacological HIF stabilization with roxadustat accelerates axon regeneration and hindlimb functional recovery following sciatic nerve injury. Together, these findings identify myeloid HIF1α as an important regulator linking immunometabolism to timely peripheral nerve repair.

**Submission summary:** Myeloid HIF1α mediates metabolic remodeling and PNS repair through non-autonomous mechanisms, linking immunometabolism to regeneration.

## Introduction

Trauma to the peripheral nervous system (PNS) is a common form of neural tissue injury that, depending on location and severity, can lead to major disability. Although the adult mammalian PNS has substantial regenerative capacity, particularly in small rodents, functional recovery is often incomplete and may be accompanied by lasting sensory and motor deficits, autonomic dysregulation, and chronic pain(*1–5*).

PNS trauma triggers a far-reaching immune response, involving both the innate and adaptive arms of the immune system. A robust and coordinated inflammatory response, followed by timely resolution, is thought to be critical for axonal regeneration and functional recovery. Limiting prolonged inflammation has been shown to mitigate chronic pain(*6–12*). Myeloid cells dominate the early immune landscape of the injured nerve. Blood-derived granulocytes, mostly neutrophils, rapidly accumulate, and peak around 24 hours after injury. They are typically enriched near the lesion site and less prominent in distal nerve segments, where severed fibers undergo Wallerian degeneration(*13–15*). Monocytes and macrophages accumulate more gradually, reaching their highest abundance between 3 and 7 days post-crush (dpc) in rodents, both at the injury site and within the distal nerve(*16–20*). Recent work revealed a spatially and temporally resolved immune landscape in the injured sciatic nerve, including multiple macrophage subpopulations with distinct localization and transcriptional signatures, including an arginase-1 (*Arg1*^+^) subpopulation highly enriched at the injury site(*16, 17, 21*).

Moreover, peripheral nerve injury initiates retrograde injury signaling in axotomized sensory neurons in dorsal root ganglia (DRGs) and motoneurons in the spinal cord segments, resulting in activation of tissue-resident macrophages in DRGs and microglia in spinal cord. Timely innervation of distal targets, such as denervated skeletal muscles, is critical for functional recovery, as prolonged denervation can lead to muscle atrophy, neuromuscular junction (NMJ) remodeling, and changes in the local immune environment(*22, 23*).

PNS trauma can disrupt the local vasculature and generate a hypoxic lesion microenvironment, particularly in the tissue bridge that forms following nerve transection. Previous work showed that hypoxic macrophages accumulate in the nerve bridge, release VEGF, and promote angiogenesis. Newly formed blood vessels then guide the migration of repair Schwann cells and their accompanying axons across the lesion(*24, 25*). More recent work showed that hypoxic macrophages release CCL3, a Schwann cell chemotactic factor important for nerve regeneration(*26*). Consistent with these findings, macrophages in the injured sciatic nerve show increased hypoxia-inducible factor 1α (HIF1α) protein levels(*24*). Although these studies establish important roles for hypoxic macrophages in vascularization and Schwann cell migration after nerve injury, it remains unclear whether myeloid HIF1α more broadly coordinates injury-induced metabolic reprogramming, macrophage functional states, axon regeneration, and functional nerve repair.

HIF1α is a master transcription factor that enables cells to adapt to hypoxia and inflammatory stimuli by controlling genes involved in energy metabolism, angiogenesis, inflammation, and tissue repair(*27–29*). Longitudinal transcriptomic analysis of naïve and injured murine sciatic nerves revealed a sharp increase in *Hif1a* expression in granulocytes, monocytes, macrophages, and endoneurial stromal cells at 1-day post-crush (1dpc) that remained elevated at 3dpc before returning toward baseline at 7dpc(*16*). Injury associated myeloid cells also upregulate prolyl hydroxylases (encoded by *Egln1-3*) that regulate HIF1α and HIF2α protein stability through oxygen dependent hydroxylation and subsequent VHL dependent proteasomal degradation(*16*). In the injured PNS, induction of *Hif1a* coincides with strongly increased expression of glycolytic genes, suggesting activation of an acute glycolytic transcriptional program in injury-associated myeloid and stromal cells (*30, 31*).

Cellular metabolism is coupled to immune-cell effector function. Classically activated inflammatory macrophages frequently increase glycolytic flux, whereas resting and reparative states exhibit greater mitochondrial oxidative capacity, although these metabolic programs are context- and tissue-dependent (*28, 32*). Importantly, metabolites generated through glycolysis and the TCA cycle, including lactate, acetyl-CoA, α-ketoglutarate, succinate, fumarate, and itaconate have been shown to act beyond their established bioenergetic roles, functioning as signaling molecules, substrates or cofactors for chromatin-modifying enzymes, and regulators of immune cell function(*33–35*). Thus, Hif1α dependent metabolic reprogramming represents a plausible mechanism by which myeloid cells adapt to the injured nerve microenvironment and regulate tissue repair.

To examine whether myeloid HIF1α contributes to PNS regeneration, we combined myeloid-specific *Hif1a* loss of function studies with pharmacological stabilization of HIFα proteins. We show that myeloid HIF1α regulates injury induced metabolic reprogramming, contributes to ARG1 induction in nerve macrophages, and promotes timely reinnervation of peripheral targets and recovery of function. Using extracellular flux analysis, targeted metabolomics, and single-cell transcriptomics, we identify myeloid HIF1α as an important regulator of immune cell metabolic reprogramming and demonstrate alterations in transcriptional responses in non-immune cells in the injured nerve niche. Our work establishes a mechanistic link between cellular metabolism and peripheral nerve regeneration.

## Results

### Generation and validation of myeloid cell-specific *Hif1a* knockout mice

HIF1α coordinates metabolic adaptation by promoting glycolysis and the pentose phosphate pathway while limiting mitochondrial oxidative metabolism (**Figure 1A**). To determine the role of injury-induced HIF1α in myeloid cells during PNS regeneration, we generated *Hif1a^flox/flox^;LysM^Cre/+^* conditional knockout (*Hif1a* cKO) mice. We selected the *LysM-Cre* driver because *Lyz2* is strongly expressed in tissue-resident macrophages of naïve PNS (**Suppl. Figure 1A**) and the majority of myeloid cells that accumulate in the sciatic nerve following sciatic nerve crush (SNC) injury (**Suppl. Figure 1B-D**). In *ROSA^mTmG/+^;LysM^Cre/+^* mice, efficient recombination in myeloid cells is observed in naïve, as well as 3 and 7 day injured sciatic nerves and dorsal root ganglia (DRGs) (**Suppl. Figure 1F-I**). In peripheral blood, *Lyz2* is highly expressed in neutrophils (*Ly6g*^+^), classical monocytes (Mo2; *Ccr2^+^, Ly6c2^+^)*, and, to a lesser extent, in patrolling nonclassical monocytes (Mo1; *Ear2^+^, Cx3cr1^+^, Ly6c2*^low^, *Ccr2*^-^) (**Suppl. Figure 1E**).

**Figure 1.**
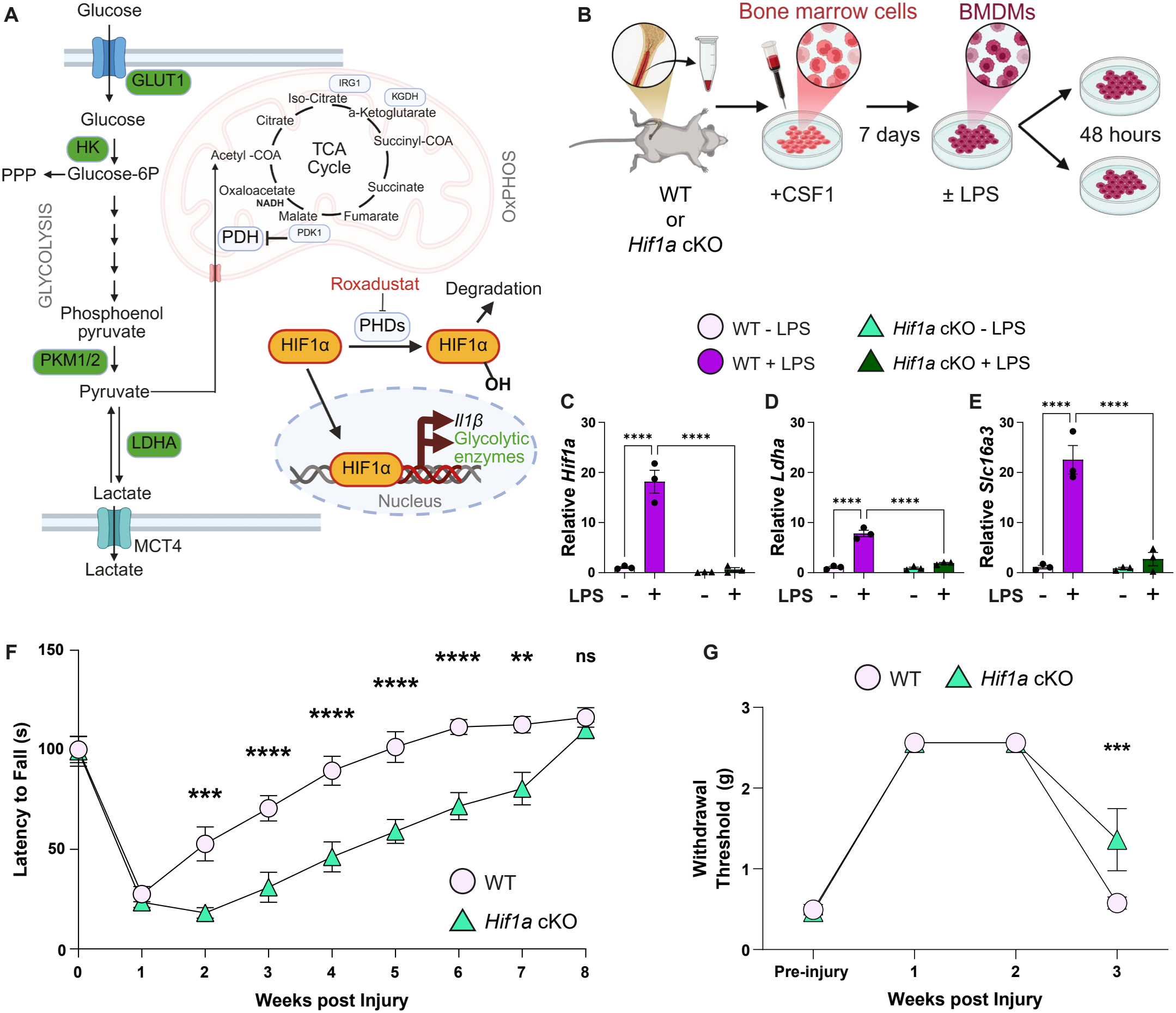
Myeloid *Hif1a* deletion attenuates LPS induced glycolytic gene expression and delays functional recovery after sciatic nerve injury. (**A**) Schematic of glucose metabolism. Glucose enters cells via glucose transporters (GLUT) and is phosphorylated to glucose-6P, which enters the pentose phosphate pathway (PPP) or glycolysis. Pyruvate can be converted to lactate or to acetyl-CoA for entry into the tricarboxylic acid (TCA) cycle. TCA cycle-generated NADH/FADH_2_ fuel mitochondrial oxidative phosphorylation (OxPHOS) and ATP production. In myeloid cells, HIF1α regulates expression of glycolytic enzymes and *Il1b*. Prolyl hydroxylase domain (PHD) enzymes hydroxylate HIF1α, promoting rapid degradation. Roxadustat inhibits PHD activity, thereby stabilizing Hif1α. (**B**) Bone marrow cells from WT and myeloid *Hif1*a cKO mice were differentiated into bone marrow-derived macrophages (BMDMs) for 7 days in the presence of CSF1, followed by culturing in the absence (-LPS) or presence (+LPS) of LPS for 48 h. (**C-E**) Relative mRNA expression of *Hif1a, Ldha,* and *Slc16a3*, measured by qRT-PCR. Expression in WT BMDMs +LPS (purple), WT BMDMs -LPS (pink), *Hif1a* cKO BMDMs +LPS (dark green), and *Hif1a* cKO BMDMs -LPS (light green). Each point represents one biological replicate; n=3 per group. Data are presented as means ± SEM; two-way ANOVA with Benjamini-Yekutieli correction. (**F**) Rotarod latency to fall before injury (week 0) and weekly for 8 weeks following sciatic nerve crush. Data are means ± SEM; n=9 mice per genotype. Two-way ANOVA with Bonferroni’s multiple comparisons between genotypes at each time point. (**G**) Hind paw mechanical withdrawal thresholds using von Frey filaments before injury and weekly for 3 weeks after sciatic nerve crush. Data are means ± SEM; n=5 WT and 4 *Hif1a* cKO mice. Two-way ANOVA with Bonferroni’s multiple comparisons between genotypes. For all statistical analyses: **P < 0.01; ***P < 0.001; ****P < 0.0001; ns, not significant. Graphics created with BioRender.com

To validate loss of *Hif1a* function, we generated bone marrow-derived macrophages (BMDMs) from wildtype (WT) and *Hif1a* cKO mice (**Figure 1B**). Upon lipopolysaccharide stimulation for 48h (+LPS), *Hif1a* mRNA was strongly induced in WT BMDMs but not in *Hif1a* cKO BMDMs (**Figure 1C**). Importantly, LPS-induced upregulation of the canonical HIF1α target genes *Ldha*, encoding lactate dehydrogenase A, and *Slc16a3*, encoding monocarboxylate transporter 4 (MCT4), was robust in WT BMDMs but minimal in *Hif1a* cKO BMDMs, as assessed by qRT-PCR (**Figure 1D, E**). These findings confirm efficient disruption of HIF1α activity in *Hif1a* cKO macrophages.

### Normal PNS development in mice deficient for Hif1a in myeloid cells

We next examined whether myeloid *Hif1a* deficiency causes PNS developmental abnormalities. Bulk RNA sequencing (RNA-seq) of lumbar (L3-L5) DRGs from naïve WT and *Hif1a* cKO mice identified few differentially expressed genes (DEGs). Pathway analysis of the top DEGs identified a reduction in genes that regulate *protein digestion and absorption* (FDR = 7.7E-6), *thyroid hormone synthesis* (FDR = 2.3E-3), and *ECM receptor interaction* (FDR = 3.5E-3) in mutants (**Suppl. Figure 1J**).

DRG expression of canonical macrophage markers, *Aif1* (Iba1) and *Adgre1* (F4/80), was unchanged between genotypes, as was the expression of genes associated with glucose metabolism (*Pkm, Ldha, Slc16a1*/MCT1, and *Slc16a3*/MCT4), and macrophage activation (*Cd68, Tnf, Ccr2, Mrc1, Tgfb1,* and *Arg1*) (**Suppl. Figure 1K**). Expression of the neuronal markers *Uchl1* (PGP9.5), *Ntrk2, Ntrk3,* (Trk receptors), the satellite glial markers *Kcnj10* and *Cdh19* (**Suppl. Figure 1K**), and markers for major DRG neuronal subtypes were also comparable (*36–38*).

Immunofluorescence (IF) staining of naïve adult sciatic nerves revealed similar numbers and distributions of F4/80+ tissue resident macrophages (**Suppl. Figure 2A, B**). Toluidine blue stained sciatic nerve cross-sections prepared from naïve mice further revealed comparable axon calibers, fiber diameters, and myelin thickness, as assessed by g ratio analysis (**Suppl. Figure 2C-F**). Together, these findings indicate that *Hif1a* cKO mice do not exhibit obvious PNS abnormalities in adulthood.

### Loss of Hif1a in myeloid cells results in delayed functional recovery following PNS injury

To determine whether myeloid *Hif1a* influences functional recovery following PNS injury, we performed longitudinal testing of adult WT and *Hif1a* cKO mice (**Figure 1F**, **1G**). On the rotarod, prior to SNC, the latency to fall did not differ between the two genotypes (**Figure 1F**). At 1-week post-SNC, both WT and *Hif1a* cKO mice exhibited a marked reduction in latency to fall compared with pre-injury performance. Although rotarod performance gradually improved in WT and *Hif1a* cKO mice, recovery in mutants was significantly delayed between 2 and 7 weeks post-SNC (**Figure 1F**). At 5 weeks post-SNC, WT mice regained pre-injury performance. In *Hif1a* cKO mice, full recovery was not observed until 8 weeks post-SNC. As an independent assessment of sciatic nerve regeneration, we used the von Frey test to monitor recovery of mechanosensation. Baseline sensitivity of naïve WT and *Hif1a* cKO mice was comparable. At 1 and 2 weeks post-SNC, no response was observed. At 3 weeks, WT mice showed a greater response than *Hif1a* cKO mice, consistent with delayed recovery of hind paw mechanosensation (**Figure 1G**). Together these findings indicate that myeloid *Hif1a* is important for timely recovery of hindlimb function following PNS injury.

### Regeneration and target innervation of sensory and motor axons is delayed in *Hif1a* cKO mice

To investigate the cellular basis of delayed functional recovery in mutants, we analyzed sensory axon regeneration in longitudinal sciatic nerve sections (**Figure 2A, B**). At 3 dpc, the density of SCG10+ axons was significantly reduced at distances of 0.5–4 mm from the crush site in *Hif1a* cKO mice compared to WT mice processed in parallel (**Figure 2C**). The crush site was identified by a sharp increase in the density of CD68+ macrophages (**Figure 2A, B**).

**Figure 2.**
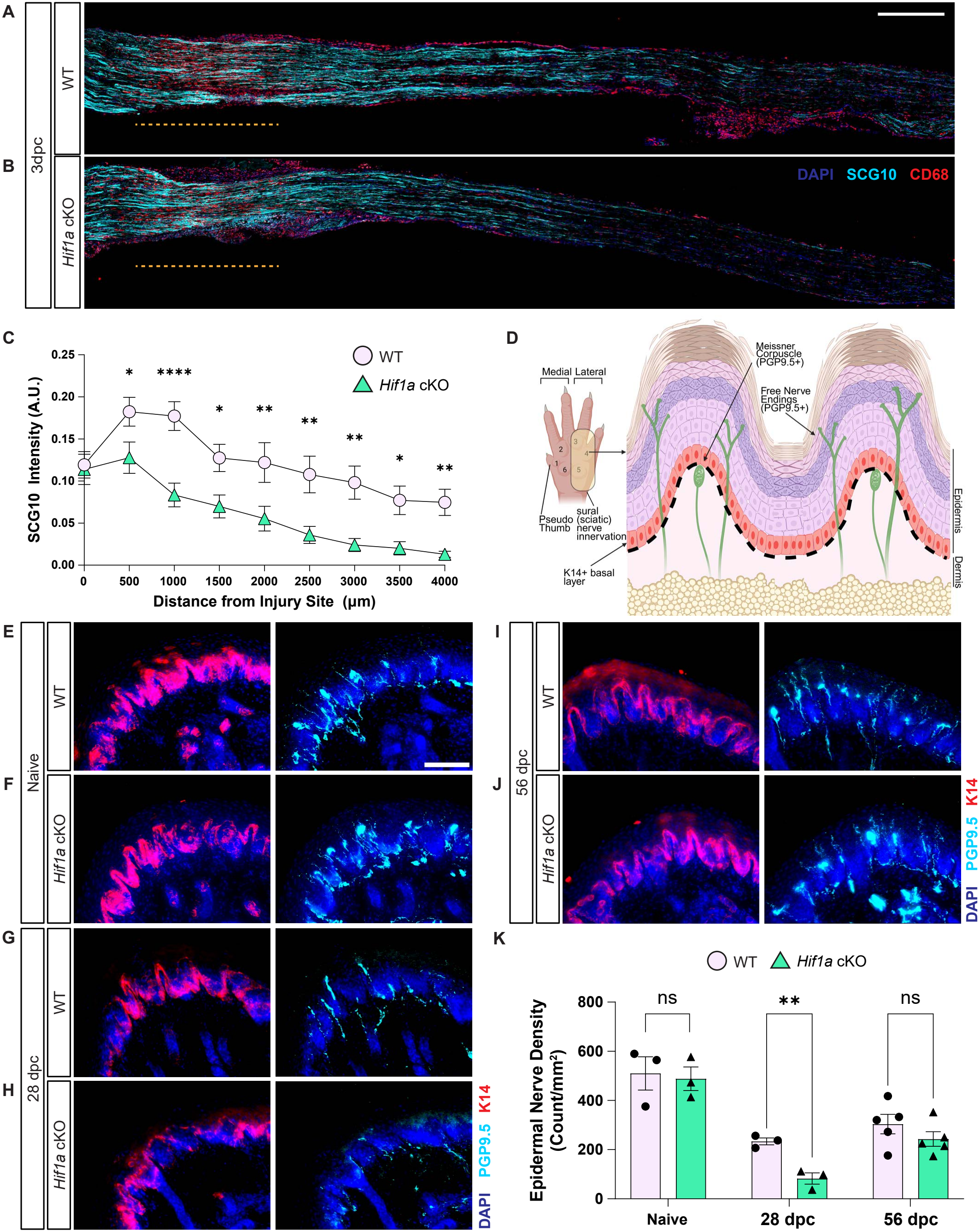
Myeloid *Hif1a* deletion impairs sensory axon regeneration and delays epidermal reinnervation. (**A–B**) Representative longitudinal sciatic nerve sections from WT (A) and *Hif1a* cKO (B) mice at 3 dpc, immuno-stained for SCG10 (cyan) and CD68 (red), with DAPI labeling nuclei. The injury site is indicated by a yellow dashed line, distal is to the right. Scale bar, 500 μm. (**C**) Mean SCG10 fluorescence intensity of nerves shown in (A-B) at 500 µm intervals starting from the beginning of the injury site and extending distally to 4,000 µm. Data are presented as mean ± SEM; Significance assessed by two-way ANOVA with Benjamini-Yekutieli correction, n=8 mice per genotype. (**D**) Illustration of mouse hindlimb paw pad with intraepidermal nerve fibers (IENFs), Meissner corpuscles and epidermal layers. (**E-J**) Representative paw pad skin sections from WT and *Hif1a* cKO mice before injury (E-F), at 28 dpc (G-H), and at 56 dpc (I-J). Sections were immunolabeled for PGP9.5 (cyan) and keratin 14 (red), with DAPI labeling nuclei. The left columns show DAPI/K14 and the right columns show DAPI/PGP9.5. Scale bar, 100 µm (**K**) Quantification of PGP9.5+ fiber density in the epidermis as shown in (E-J). Fiber density was quantified in the area above the anti-K14 labeled basal layer. Data are means ± SEM; statistical significance determined by two-way ANOVA with Benjamini-Yekutieli correction, n=3-5 mice per genotype. For all statistical analyses: *P < 0.05; **P < 0.01; ****P < 0.0001; ns, not significant. Graphics created with BioRender.com

To assess sensory target reinnervation in the hind paw, axial sections of the palmoplantar skin that include foot pads 3, 4, and 5 were prepared (**Figure 2D**). For visualization of intraepidermal nerve fibers (IENFs) and the basal layer of the epidermis, anti-PGP9.5 and anti-keratin 14 (K14) double labeling was used. In foot pads of naïve WT and *Hif1a* cKO mice, prominent innervation of Meissner corpuscles, located in the dermal papillae below the K14⁺ epidermis, was observed (**Figure 2E, F**). PGP9.5⁺ free sensory nerve endings in the more superficial layers of the epidermis were comparable between genotypes, and quantification of IENF density revealed no differences between genotypes (**Figure 2K**). At 28 dpc, however, IENF density was significantly reduced in *Hif1a* cKO foot pads compared to WT foot pads (**Figure 2G, H, K**). By 56dpc, IENF density was indistinguishable between genotypes (**Figure 2I-K**), indicating that sensory target reinnervation is delayed in *Hif1a* cKO mice but reaches WT levels at this time point.

To assess motor axon target reinnervation, we analyzed neuromuscular junction (NMJ) innervation in the extensor digitorum longus (EDL) muscle in a longitudinal study (**Figure 3A**). In uninjured WT and *Hif1a* cKO mice (baseline), no differences in NMJ innervation were observed, as assessed by anti-synapsin and α-bungarotoxin (BTX) co-labeling (**Figure 3B-D**)(*39*). At 14 and 28dpc, both genotypes showed partial reinnervation, but the proportion of reinnervated NMJs was significantly higher in WT than in *Hif1a* cKO mice (**Figure 3E-J**). At 56dpc, NMJ innervation was fully restored and comparable between genotypes (**Figure 3K-M**). The delayed reinnervation of both sensory and motor targets closely paralleled the delayed recovery of motor performance observed in the rotarod test, suggesting that delayed axonal regeneration and target reinnervation contribute to functional deficits in *Hif1a* cKO mice.

**Figure 3.**
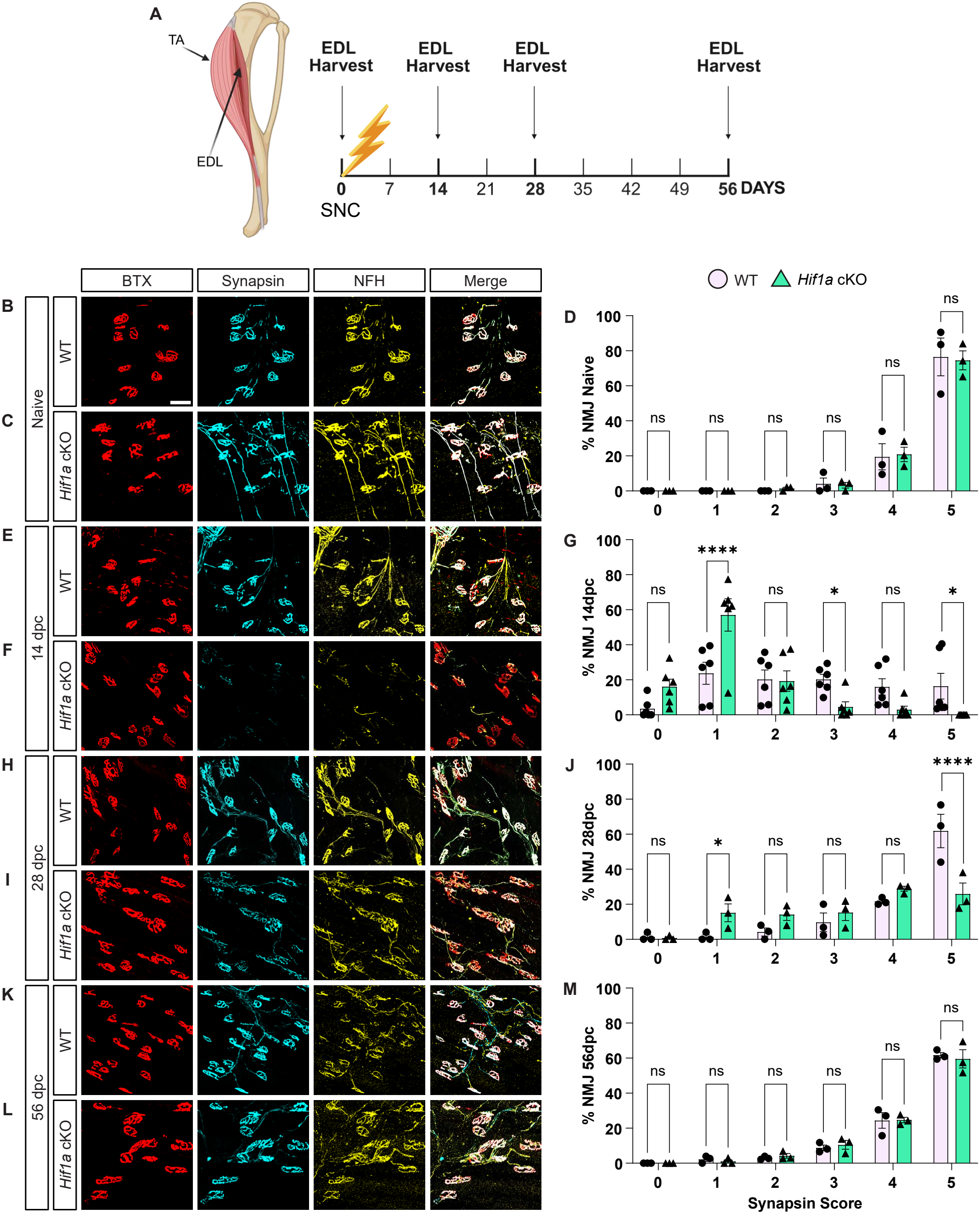
Myeloid *Hif1a* deletion delays neuromuscular junction reinnervation following sciatic nerve crush injury. (**A**) Schematic representation of the extensor digitorum longus (EDL) and tibialis anterior (TA) muscles and experimental timeline of tissue harvest. (**B, C**) Representative images of whole-mount EDL muscles from naïve WT and *Hif1a* cKO mice stained with bungarotoxin (BTX/red), Synapsin (cyan), and Neurofilament-Heavy (NFH/yellow). (**D**) Quantification of naïve EDL muscle NMJ innervation shown in (B,C). NMJs were assigned scores from 0 to 5 based on the degree of synaptic reinnervation, with the complete scoring criteria provided in Materials and Methods. Data are means ± SEM; two-way ANOVA with Benjamini-Yekutieli correction, n=3 mice per genotype. (**E, F**) Representative images of whole-mount EDL muscles from 14 dpc WT and *Hif1a* cKO mice stained with BTX, Synapsin, and NFH. (**G**) Quantification of 14 dpc EDL muscle NMJ innervation shown in (E,F) via Synapsin score per genotype. Data are means ± SEM; two-way ANOVA with Benjamini-Yekutieli correction, n=6 mice per genotype. (**H, I**) Representative images of whole-mount EDL muscles from 28 dpc WT and *Hif1a* cKO mice stained with BTX, Synapsin, and NFH. (**J**) Quantification of 28 dpc EDL muscle NMJ innervation shown in (H,I) via Synapsin score per genotype. Data are means ± SEM; two-way ANOVA with Benjamini-Yekutieli correction, n=3 mice per genotype. (**K, L**) Representative images of whole-mount EDL muscles from 56 dpc WT and *Hif1a* cKO mice stained with BTX, Synapsin, and NFH. (**M**) Quantification of 56 dpc EDL muscle NMJ innervation shown in (K,L) via Synpsin score per genotype revealed no significant genotype differences. Data are means ± SEM; two-way ANOVA with Benjamini-Yekutieli correction, n=3 mice per genotype. For all statistical analyses: *P < 0.05; ****P < 0.0001; ns, not significant. Scale bars in all panels, 50 μm. Graphics created with BioRender.com

To assess potential morphological differences in regenerated fibers, including axon caliber, myelin thickness relative to axon diameter (g ratio), and fiber diameter, we prepared transverse sections of plastic-embedded sciatic nerve trunks at 49dpc. Semi-thin, toluidine blue-stained sections of distal nerves were used for quantitative morphometry (**Suppl. Figure 2G, H**). Analysis revealed no significant differences in the average axon caliber, fiber diameter, or g ratio between genotypes (**Suppl. Figure 2I-K**). Axon caliber distributions were likewise comparable between genotypes (**Suppl. Figure 2L**). Together, these analyses indicate that regenerated axons exhibit comparable morphology and myelination in WT and *Hif1a* cKO mice at 49dpc.

### Myeloid *Hif1a* is not required for induction of regeneration-associated genes in axotomized DRG neurons

Delayed regeneration of sensory neurons may reflect delayed induction of neuron intrinsic growth programs. Analysis of sciatic DRGs harvested from 3d-injured WT and *Hif1a* cKO mice revealed comparable increases in ATF3, Sprr1a, and pSTAT3 immunoreactivity among genotypes (**Figure 4A-D**, **4F, G)**. Moreover, SNC resulted in a similar increase in F4/80 immunoreactivity in axotomized DRGs in both genotypes (**Figure 4E, H**).

**Figure 4.**
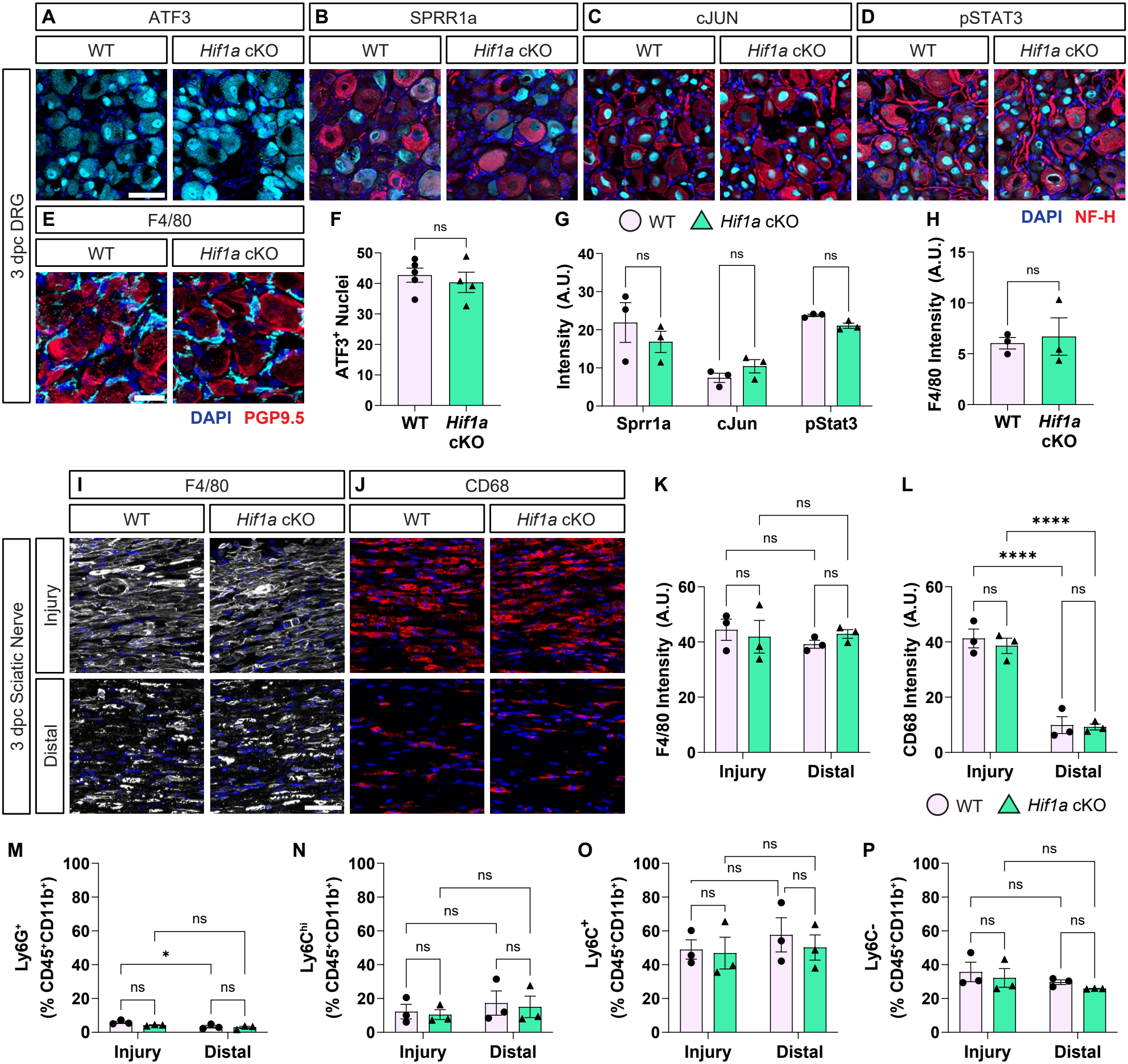
Myeloid *Hif1a* deletion largely preserves DRG injury responses and myeloid cell composition after sciatic nerve crush. (**A-E**) Representative sections of lumbar DRGs from WT and *Hif1a* cKO mice at 3 dpc, immunostained for ATF3 (A), SPRR1A (B), cJUN (C), pSTAT3 (D), F4/80 (E), all in cyan. Neurons are stained with anti-NF-H (B-D) or anti-PGP9.5 (E), all in red. Scale bars, 50 µm (A-D) and 25 µm (E). (**F**) Quantification of ATF3^+^ nuclei shown in (A) per field of view (FOV). Data are means ± SEM. Student’s t-test; n=5 mice per group. (**G**) Quantification of fluorescence intensity for SPRR1A, c-Jun, and pSTAT3 shown in (B-D). Data shown are means ±SEM. Two-way ANOVA with Benjamini-Yekutieli correction n=3 mice per genotype. (**H**) Quantification of F4/80 fluorescence intensity per FOV shown in (E). Data shown are means ± SEM. Student’s t-test; n=3 mice per group. (**I, J**) Representative longitudinal sciatic nerve sections of WT and *Hif1a* cKO mice at 3 dpc stained with F4/80 (white) and anti-CD68 (red). Injury site and distal nerve segments are shown separately. Scale bar, 50 μm. (**K, L**) Quantification of F4/80 (K) and CD68 (L) fluorescence intensity per FOV at injury site and distal nerve shown in (I, J). Data shown are means ± SEM. Two-way ANOVA with Benjamini-Yekutieli correction; n=3 mice per group. (**M-P**) Flow cytometric analysis of myeloid cell populations in WT and *Hif1a* cKO sciatic nerve segments, containing the injury site (injury) or distal nerve (distal) harvested at 3 dpc. Ly6G+ neutrophils (M), Ly6C^hi^ monocytes (N), Ly6C^+^ maturing macrophages (O), and Ly6C^-^ mature macrophages (P) are shown as a percentage of CD45^+^CD11b^+^ myeloid cells. Data are means ± SEM. Two-way ANOVA with Benjamini-Yekutieli correction, n=3 mice per genotype. For all statistical analyses: *P < 0.05; ****P < 0.0001; ns, not significant.

Although a modest loss of sensory neurons following SNC has been reported (*40*), TUNEL staining of naïve and axotomized L4 DRGs showed no genotype-dependent differences in cell death (**Suppl. Figure 3A, B**). To ask if primary DRG neurons prepared from WT and *Hif1a* cKO mice exhibit similar growth capacities, ganglia were dissociated and neurons cultured for 24 h. Quantification of the longest axon of anti-NF200 stained cultures did not reveal genotype-specific differences (**Suppl. Figure 3C, D**). Together these studies indicate that the delayed regeneration of sensory neurons in injured *Hif1a* cKO mice is not due to impaired induction of neuron intrinsic growth programs, increased DRG neuron death, or inability of injured DRG neurons to rapidly extend axons. Delayed axon regeneration observed in injured *Hif1a* cKO mice may be due to delayed clearance of cellular debris, including degenerated myelin. We therefore stained sections of injured nerve with Fluoromyelin and anti-CD68. However, quantification of Fluoromyelin staining, at the nerve injury site or in distal nerve, did not reveal genotype dependent differences (**Suppl Figure 3E, F**).

### Hif1a deficiency does not alter myeloid cell composition in the injured PNS

To determine whether *Hif1a* deletion alters myeloid cell accumulation or abundance of CD68^+^ phagocytic cells following SNC, we stained longitudinal nerve sections with F4/80 and anti-CD68 (**Figure 4I, J**). While markers robustly labeled myeloid cells at the nerve injury site, and to a lesser extent in the distal nerve, no genotype-dependent differences were observed (**Figure 4K, L**).

As an independent method to assess immune profiles, we performed flow cytometry of sciatic nerve tissue of WT and *Hif1a* cKO mice (gating strategy shown in **Suppl. Figure 4A-F**). Because the immune environment in the injured nerve shows location-specific differences, we separately analyzed 3 mm nerve segments containing either the injury site or the adjacent distal nerve. At 3dpc, there was a modest increase in total live cell counts at the nerve injury site of WT mice, compared to *Hif1a* cKO mice, but not in the distal nerve (**Suppl. Figure 4C, G**). Nonimmune, (CD45-CD11b-) cell counts were also reduced at the injury site in *Hif1a* cKO mice (**Suppl. Figure 4H**), while CD45+ leukocytes (**Suppl. Figure 4I**) or CD45+CD11b- lymphocytes did not show genotype-specific changes (**Suppl. Figure 4J**). Upon normalization to location-specific total myeloid cell counts, there were no genotype-dependent differences in neutrophils (Ly6G^+^), monocytes (Ly6C^hi^), maturing monocytes (Ly6C^+^), and macrophages (Ly6C^neg^) (**Figure 4M-P**). Because the *LysM-cre* driver is broadly active in myeloid cells, we also analyzed spleen and bone marrow immune cell composition. Flow cytometry revealed no differences in splenic myeloid or lymphocyte populations between genotypes (**Suppl. Figure 4L**). In bone marrow, however, *Hif1a* cKO mice exhibited a modest but significant increase in Ly6G^+^ granulocytes and a reduction in Ly6G^-^ myeloid cells (**Suppl. Figure 4K**).

Together, immunohistochemistry and flow cytometry demonstrate that loss of myeloid *Hif1a* does not substantially alter the abundance or relative distribution of myeloid cells in spleen or injured nerve, although modest changes in bone marrow myeloid composition were detected.

### Hif1a deletion attenuates the glycolytic burst in BMDMs and injured sciatic nerve myeloid cells

To define the metabolic consequences of *Hif1a* deletion in myeloid cells, we used primary BMDMs from WT and *Hif1a* cKO mice to measure glycolytic flux, mitochondrial OxPHOS and changes in gene expression using a combination of qRT-PCR, Seahorse XF, targeted metabolomics, Western blotting, and bulk RNA-sequencing (**Figure 5A**). BMDMs were treated with LPS (+LPS) or without LPS (-LPS). Consistent with previous studies of WT BMDMs +LPS, Seahorse XF analysis showed a strong increase in the extracellular acidification rate (ECAR), consistent with increased glycolytic activity and lactate production (**Figure 5B**)(*41*). In parallel cultures of *Hif1a* deficient BMDMs +LPS, ECAR was significantly reduced, indicating glycolytic flux is strongly reduced (**Figure 5B, D**). Inhibition of mitochondrial ATP synthase (complex V) with oligomycin further increased glycolytic flux in WT BMDMs +LPS, but not *Hif1a*-deficient BMDMs +LPS, confirming defective glycolytic compensation in mutants (**Figure 5B**). ECAR was sensitive to treatment with 2-deoxy-glucose (2-DG) (**Figure 5B**). At baseline, BMDMs -LPS, ECAR was low and comparable between WT and *Hif1a*-deficient cultures, consistent with the predominantly oxidative metabolism of resting macrophages (**Figure 5D**).

**Figure 5.**
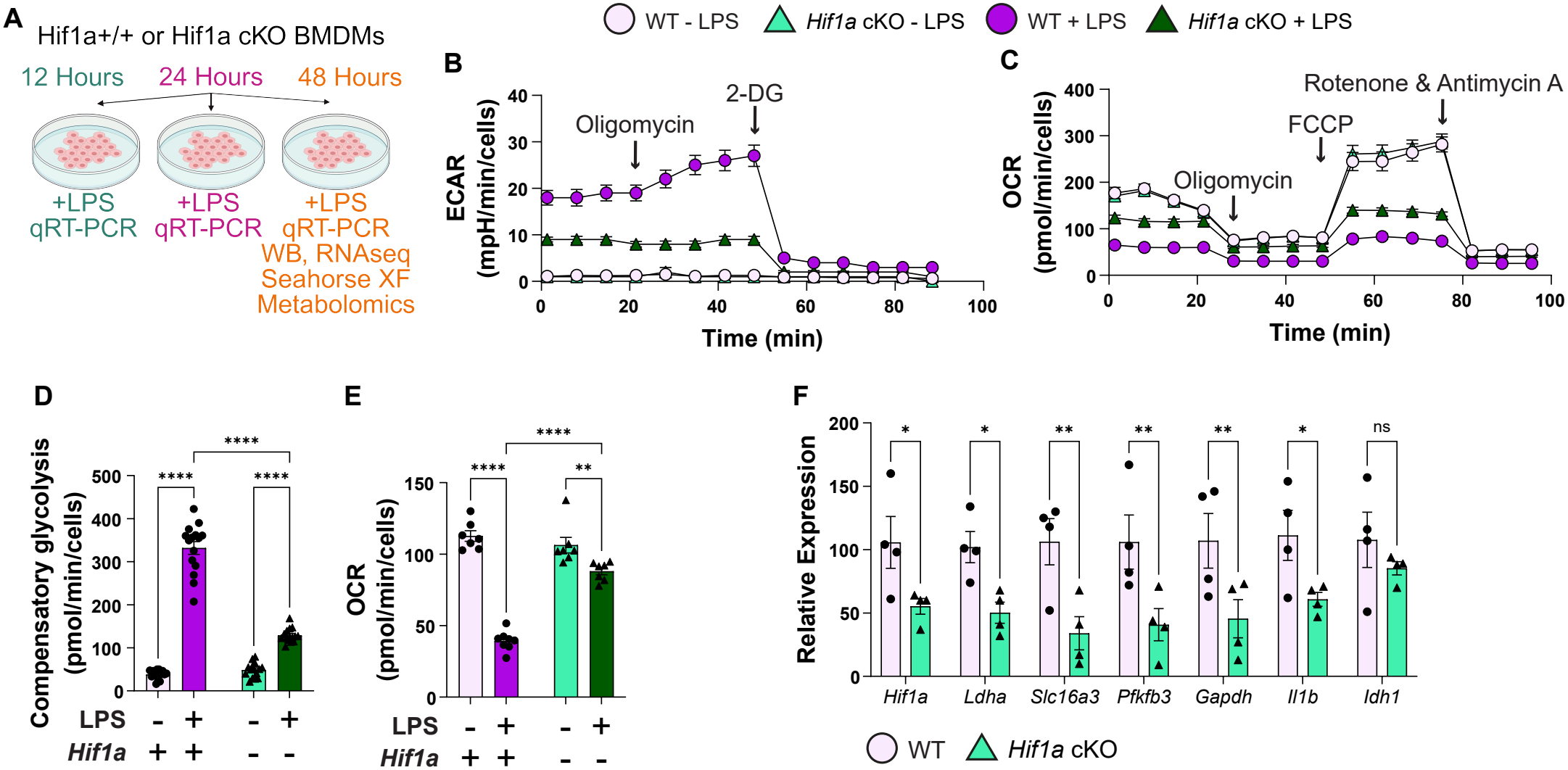
*Hif1a* drives glycolytic reprogramming in BMDMs and glycolytic gene expression in injured sciatic nerve. (**A**) Experimental workflow for treatment and collection of WT and *Hif1a* cKO BMDMs. Cells were collected at 12, 24, and 48h after LPS addition, together with parallel processed untreated controls. (**B-E**) Seahorse XF extracellular flux analysis of WT and *Hif1a* cKO BMDMs ±LPS for 48 h. Extracellular acidification rate (ECAR) traces (B), oxygen consumption rate (OCR) traces (C), compensatory glycolysis (D), and basal or maximal respiration (E) are shown. Arrows in (B) and (C) mark time of addition of indicated compounds. Normalized rates; data are means ± SEM from n=3 independent BMDM preparations per group. Two-way ANOVA with Benjamini-Yekutieli correction. 2-DG, 2-Deoxy-D-glucose; FCCP, carbonyl cyanide-p-trifluoromethoxyphenylhydrazone. (**F**) qRT-PCR relative expression of *Hif1a, Ldha, Slc16a3, Pfkfb3, Gapdh, Il1b* and *Idh1*, normalized to *Rpl13a*, in sciatic nerve segments containing the injury site, collected from WT and *Hif1a* cKO mice at 3pc. Data are means ± SEM; two-way ANOVA with Benjamini-Yekutieli correction, n=4 mice per genotype. For all statistical analyses: *P < 0.05; **P < 0.01; ****P < 0.0001; ns, not significant.

To assess mitochondrial function in BMDMs, we measured the oxygen consumption rate (OCR) using the Seahorse XF (**Figure 5C**). At baseline, BMDMs -LPS, the OCR was comparable between genotypes (**Figure 5E**). In the mitochondrial stress test of WT BMDMs +LPS, OCR was reduced, consistent with suppression of mitochondrial oxidative metabolism. In contrast, OCR remained elevated in *Hif1a*-deficient BMDMs +LPS, indicating a failure to reprogram from OxPHOS to glycolysis (**Figure 5C, E**). Maximal respiration, induced by FCCP in the absence of LPS, was similar between WT and *Hif1a*-deficient BMDMs, indicating preserved maximal respiratory capacity and mitochondrial health (**Figure 5C**). Upon LPS stimulation, the OCR remained significantly elevated in *Hif1a* deficient BMDMs, compared to parallel processed WT BMDMs (**Figure 5E**).

To examine whether similar changes in metabolic activity occur in injured *Hif1a* cKO peripheral nerve tissue, we analyzed the expression of genes associated with glycolysis and lactate production in sciatic nerve segments of WT and *Hif1a* cKO mice. At 3dpc, nerve segments that included the injury site were dissected and analyzed by qRT-PCR. Compared to WT, *Hif1a* cKO nerves showed reduced expression of *Hif1a, Ldha, Slc16a3, Pfkfb3, Gapdh*, and *Il1b* (**Figure 5F**), mirroring the attenuated glycolytic induction observed in *Hif1a* deficient BMDMs +LPS. Notably, *Idh1*, an isocitrate metabolizing enzyme was not significantly altered between genotypes (**Figure 5F**). Together, these findings suggest that myeloid *Hif1a* is an important regulator of glycolytic reprogramming in acutely injured PNS tissue. Studies also underscore a conserved function for myeloid *Hif1a* in metabolic reprogramming in injured nerve tissue and LPS-stimulated BMDMs.

### Metabolomic profiling reveals impaired glycolytic, pentose phosphate pathway, and TCA-cycle remodeling in Hif1a-deficient macrophages

To further assess Hif1α mediated metabolic reprogramming in myeloid cells, we quantified intracellular and extracellular metabolites in WT and *Hif1a* deficient BMDMs under resting (-LPS) and activated (+LPS) conditions, we used targeted metabolomics. Analysis focused on metabolites associated with glycolysis, the PPP, the TCA cycle, and arginine metabolism (**Suppl. Figure 5A**). At baseline, *Hif1a* deficient BMDMs exhibited reduced intracellular levels of the glycolytic intermediate 2-phosphoglycerate and the TCA associated metabolites *trans*-aconitic acid and citrate. Together with elevated *cis*-aconitic acid and succinate compared to WT BMDMs, suggesting altered mitochondrial substrate utilization under resting conditions (**Suppl. Figure 5B**).

Upon LPS treatment, WT BMDMs underwent a pronounced glycolytic switch, characterized by marked increases in glucose-6P, fructose-6P, fructose-1,6-biP, dihydroxyacetone phosphate, and lactate, indicative of increased glycolytic activity and conversion of pyruvate to lactate (**Suppl. Figure 5B**), consistent with our ECAR data (**Figure 5B**). The simultaneous increase in D-ribose-5P and sedoheptulose-7P, indicative of activation of the PPP. WT BMDMs also showed a striking rise in TCA metabolites, including *cis-*aconitate, succinate, citrate, malate, and itaconate and simultaneous reductions in α-ketoglutarate and *trans*-aconitate (**Suppl. Figure 5B**). The increase in succinate, a known HIF1α stabilizer (*34*), together with loss of α-ketoglutarate, is characteristic of fragmentation of the TCA cycle in inflammatory macrophages (**Suppl. Figure 5A**)(*34, 42*). Furthermore, depletion of intracellular L-arginine and reciprocal elevation of citrulline indicate elevated arginine utilization, including NOS associated conversion of arginine to citrulline (**Suppl. Figure 5B**).

In marked contrast, *Hif1a* deficient BMDMs showed only a partial glycolytic response to LPS. Increases in glucose-6P, fructose-6P, fructose-1,6-biP, dihydroxyacetone phosphate, pyruvate, lactate, and D-ribose-5P were blunted. *Hif1a* deficient BMDMs failed to increase *cis*-aconitate or accumulate succinate and instead showed elevated citrate and malate, consistent with preservation of the TCA cycle, rather than adoption of the typical fragmentation at the citrate to aconitate and succinate to fumarate conversions (**Suppl. Figure 5A, B**). Notably, intracellular L-arginine remained elevated following LPS stimulation, whereas citrulline accumulation was minimal, consistent with impaired iNOS associated arginine metabolism. Together, metabolomics studies show that *Hif1a* is required for full glycolytic, PPP, TCA cycle, and arginine metabolic reprogramming characteristic of LPS stimulated macrophages (**Suppl. Figure 5B**)(*43*).

Analysis of extracellular metabolites further supports these conclusions (**Suppl. Figure 5C**). In WT BMDMs +LPS, the culture medium accumulated lactate, citrate, itaconate, and citrulline, while arginine was strongly depleted, reflecting glycolytic overflow, citrate export, itaconate secretion, and activation of the arginine/citrulline/NO pathway. In contrast, *Hif1a* deficient BMDMs +LPS secreted only modest amounts of lactate and depleted the medium of pyruvate, α-ketoglutarate, succinate, and malate, indicative of relative preservation of mitochondrial respiration enhanced (**Suppl. Figure 5C**). Together, intracellular and extracellular metabolic profiles indicate that *Hif1a* deficient BMDMs fail to activate the high-glycolytic, citrate- and itaconate-releasing inflammatory metabolic program characteristic of WT BMDMs and instead retain features of a more oxidative, homeostatic metabolic state.

### Hif1a amplifies macrophage metabolic and transcriptional programs associated with a pro-inflammatory state

To further link metabolic changes to transcriptional programs and myeloid cell activation state, we performed bulk RNA-seq of WT and *Hif1a* cKO BMDMs under resting (-LPS) and activated (+LPS for 48h) conditions. Under resting conditions, *Hif1a*-deficient versus WT BMDMs exhibit few differences in gene expression and no changes in glycolytic enzymes (**Figure 6A** and **Suppl. Figure 5D**). WT BMDMs ±LPS showed a strong induction of glycolytic (**Figure 6A**) and elevated levels of the proinflammatory gene products *Il1b, Nos2, Cxcl1, Cxcl2, Cxcl3, Il6, Il12a, Csf3, Saa3, Tnf, Fpr1, and Fpr2* (**Figure 6B; Suppl. Figure 5E**). Analysis of transcriptomics datasets further revealed that 48h of LPS exposure of WT BMDMs resulted in upregulation of *Arg1* and *Il10* (**Suppl. Figure 5E**) and downregulation of several homeostatic genes including *Mrc1, Itgax, Cd83, Cd28, Il7r, Sulf2, Chst3, Fat3* and *Serpinb1c,* consistent with a transition toward a pro-resolving state, an adaptation known as LPS tolerance (**Suppl. Figure 5E**). In contrast, LPS-treated *Hif1a*-deficient BMDMs failed to induce glycolytic gene products (**Figure 6A; Suppl. Figure 5F**), hypoxia response genes (*Bnip3, Egln1, Egln3,* and *Fam162a*), and expression of proinflammatory mediators was blunted, but not abrogated when compared to parallel treated WT BMDMs (**Figure 6B**).

**Figure 6.**
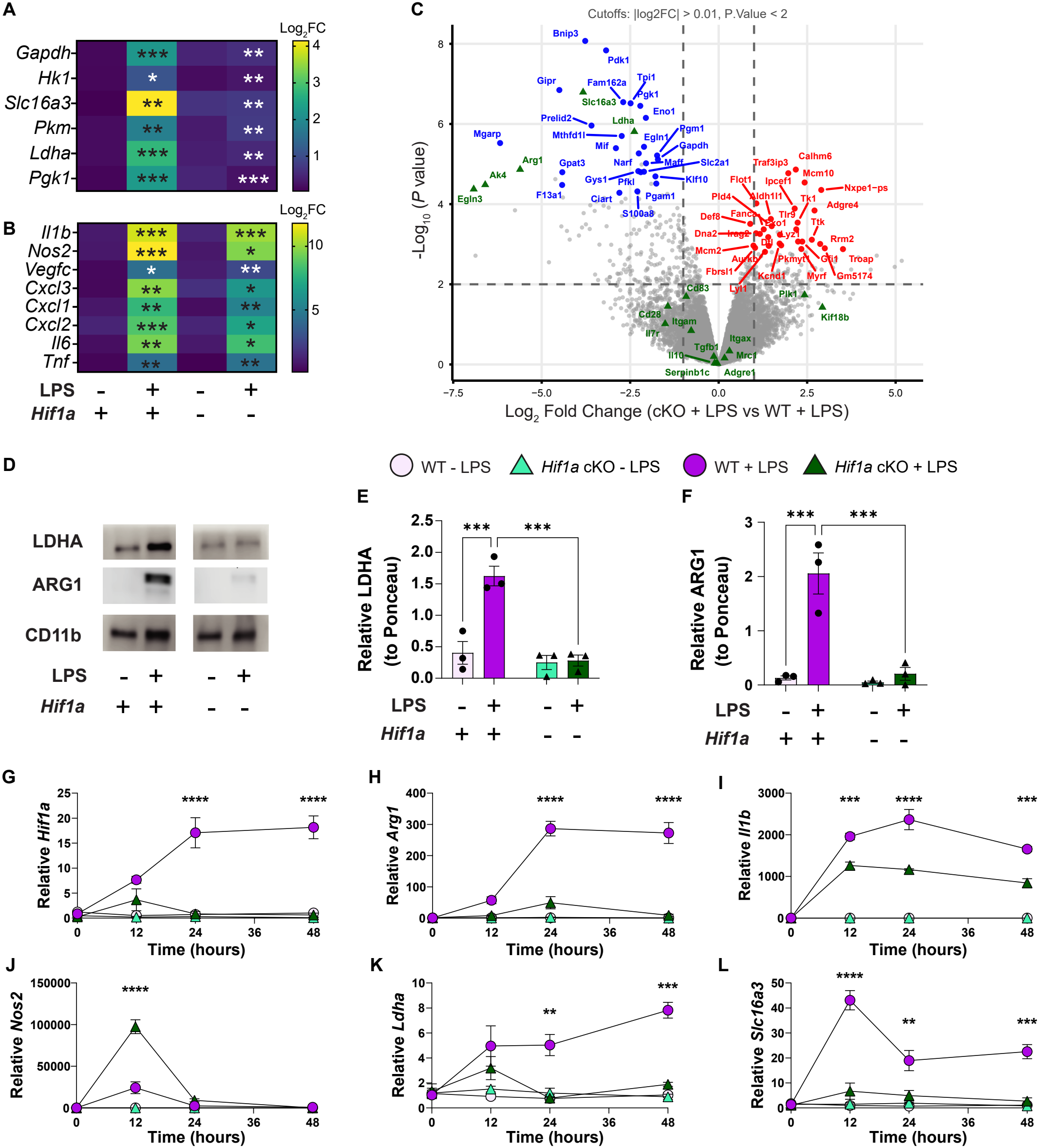
*Hif1a* regulates metabolic and inflammatory gene expression in LPS activated BMDMs. (**A, B**) Heatmaps of selected metabolic genes (A) and inflammatory response genes (B) from bulk RNA-seq analysis of WT and *Hif1a* cKO BMDMs ±48 h LPS. Colors represent log_2_ fold changes; n=3 mice per group. (**C**) Volcano plot comparing bulk RNA-seq data of LPS-treated *Hif1a* cKO and WT BMDMs. Differential expression assessed using Limma in R, n=3 mice per group. Red and blue indicate top upregulated and downregulated genes in *Hif1a* mutants. Manually selected genes related to macrophage activation and glycolysis are highlighted in green. (**D**) Western blot of LDHA, ARG1, and CD11b of WT and *Hif1a* cKO BMDMs ±LPS. Representative of n=3 biological replicates per group. (**E, F**) Expression of LDHA (E) and ARG1 (F), relative to total protein (Ponceau staining) from Western blot data presented in (D), shown as means ± SEM. Two-way ANOVA with Benjamini-Yekutieli correction; n=3 mice per group. (**G-L**) Time course analysis of *Hif1a* (G), *Arg1* (H), *Il1b* (I), *Nos2* (J), *Ldha* (K), and *Slc16a3* (L) expression in WT and *Hif1a* cKO ±LPS BMDMs. Expression was assessed by qRT-PCR and normalized to *Rpl13a.* Data are means ±SEM; n=3 mice per condition and time point. Statistical comparisons shown are between WT+LPS and *Hif1a* cKO +LPS. Two-way ANOVA with Tukey’s multiple comparison test. For all statistical analyses: *P < 0.05; **P < 0.01; ***P < 0.001; ****P < 0.0001.

A volcano plot of *Hif1a*-deficient BMDMs +LPS vs WT BMDMs +LPS shows that *Hif1a* is required for induction of the metabolic genes *Aldoc, Pdk1, Slc16a3, Ak4, Egln3, Ankrd37,* and *Mgarp* (**Figure 6C**). In *Hif1a* deficient BMDMs, multiple tissue remodeling genes (*Mmp9, Mmp13, Cxcl3, Csta2, P4ha2, Pf4, F13a1, Rcor2,* and *Prelid2*) are reduced. Notably, *Hif1a*-deficient BMDMs +LPS showed reduced induction of *Arg1* expression (**Figure 6C; Suppl. Figure 5F**). Reduced induction of *Ldha* and *Arg1* transcripts in LPS stimulated *Hif1a*-deficient BMDMs was independently validated by Westen blotting (**Figure 6D-F**) and is in line with metabolomics studies (**Suppl. Figure 5B, C**). Finally, several genes involved in cell cycle progression, DNA synthesis (*Mcm10, Rrm2, Tk1, Pclaf*), chromosome replication/cohesion (*Esco2, Dscc1*), mitotic spindle and checkpoint (*Ttk, Spc24, Kntc1, Kif4*), and mitotic progression (*Ube2c, Pbk, Troap*) were elevated in *Hif1a*-deficient BMDMs +LPS, indicating aberrant increases in cell cycle/mitotic transcriptional programs (**Figure 6C; Suppl. Figure 5F**).

Pathway analysis of top 100 differentially expressed genes (DEG) between WT BMDMs ±LPS revealed strong enrichment of canonical pro-inflammatory signaling pathways, including *TNF signaling pathway* (FDR =4.259e-07), *IL17 signaling* (FDR =1.194e-05), *Malaria* (FDR =1.874e-04)*, Legionellosis* (FDR =1.408e-03) and *NF-kappa signaling pathway* (FDR =1.838e-03). (**Suppl. Figure 6A**). Pathway analysis of the top 100 DEGs of *Hif1a* deficient BMDMs ±LPS identified overlapping, yet distinct, pathways including *TNF signaling pathway* (FDR =1.094e-07), *Malaria* (FDR =1.819e-07), *Influenza A* (FDR =2.076e-05), *HSV1 infection* (FDR =6.6e-05), and *African trypanosomiasis* (FDR =6.6e-05) (**Suppl. Figure 6B**). Pathway analysis of the 100 most upregulated DEGs between WT and *Hif1a* deficient BMDMs +LPS, revealed far greater induction of *glycolysis* (FDR =1.957e-12), *Hif1a signaling pathway* (FDR =5.518e-10), *central carbon metabolism in cancer* (FDR =1.729e-09), *biosynthesis of amino acids* (FDR =1.37e-07), and *carbon metabolism* (FDR =1.973e-07) in WT (**Suppl. Figure 6D**). Conversely, comparison of the top 100 DEGs between *Hif1a*-deficient BMDMs +LPS vs WT BMDMs +LPS, revealed elevated *homologous recombination* (FDR =5.28e-06), *cell cycle* (FDR =5.28e-06), *Fanconi anemia pathway* (FDR =1.32e-03), *p53 signaling pathway* (FDR =3.861e-03), and *DNA replication* (FDR =6.051e-03) in mutants (**Suppl. Figure 6F**). Together, this suggests that *Hif1a* is not required for acquisition of a pro-inflammatory state; however, is essential for full metabolic and transcriptional maturation of inflammatory macrophages and their subsequent transition toward a pro-resolving, *Arg1*^+^ phenotype.

### Hif1a is required for robust Arg1 induction and temporal coordination of inflammatory gene expression in BMDMs

Our metabolomic and transcriptomic analyses indicate that upon prolonged LPS treatment, WT BMDMs acquire LPS tolerance, characterized by metabolic adaptation and changes in inflammatory gene expression, including robust induction of *Arg1*(*44, 45*). These transitions seem to fail in *Hif1a* cKO BMDMs. To assess the temporal dynamics of gene expression, we performed longitudinal qRT-PCR of WT and *Hif1a* deficient BMDMs stimulated with LPS for 0, 12, 24, and 48h (**Figure 5A**). At baseline (0h), WT and *Hif1a* deficient BMDMs exhibited low levels of *Hif1a*, *Arg1*, *Il1b*, *Nos2*, *Ldha*, and *Slc16a3* (**Figure 6G-L**). LPS treated WT BMDMs showed robust induction of *Hif1a, Ldha*, and *Slc16a3*, whereas their induction was markedly attenuated in *Hif1a* deficient BMDMs (**Figure 6G,K,L**). Similarly, *Il1b* was rapidly induced in both genotypes, but reached higher expression levels in WT BMDMs (**Figure 6I**). Interestingly, *Nos2* expression peaked at 12h following LPS stimulation in both genotypes, but was markedly higher in *Hif1a* deficient BMDMs, indicating that loss of *Hif1a* does not uniformly suppress inflammatory gene expression (**Figure 6J**). In contrast, *Arg1* was strongly induced after 24 h in WT BMDMs and remained elevated at 48 h, whereas its expression remained low at all time points in *Hif1a* deficient BMDMs (**Figure 6H**). Together, these findings demonstrate that Hif1a is required for robust induction of glycolytic genes and *Arg1*, while differentially regulating inflammatory mediators, including *Il1b* and *Nos2*. Thus, rather than uniformly attenuating inflammatory activation, loss of Hif1a disrupts the temporal coordination of metabolic and inflammatory transcriptional responses and impairs the acquisition of an *Arg1^+^* macrophage state following prolonged LPS stimulation.

### Hif1a deficiency in myeloid cells triggers a more proinflammatory nerve microenvironment

To assess the impact of myeloid specific *Hif1a* deletion on gene expression in individual cells of 3-day injured PNS tissue, we performed scRNA-seq on micro-dissected sciatic nerve segments harboring the injury site or distal nerve (**Figure 7A**). Single-cell transcriptomes obtained from injured nerves of *Hif1a* cKO mice were used for comparison with scRNA-seq datasets of 3dpc WT mice injury site and distal nerve (*15, 16*). Myeloid populations, including Mo (*Ly6c2, Chil3, Van*), several Mac subpopulations, granulocytes (GC), monocyte-derived dendritic cells (MoDC), classical dendritic cells (cDC), and plasmacytoid dendritic cells (pDC) were present in both genotypes (**Figure 7B**).

**Figure 7.**
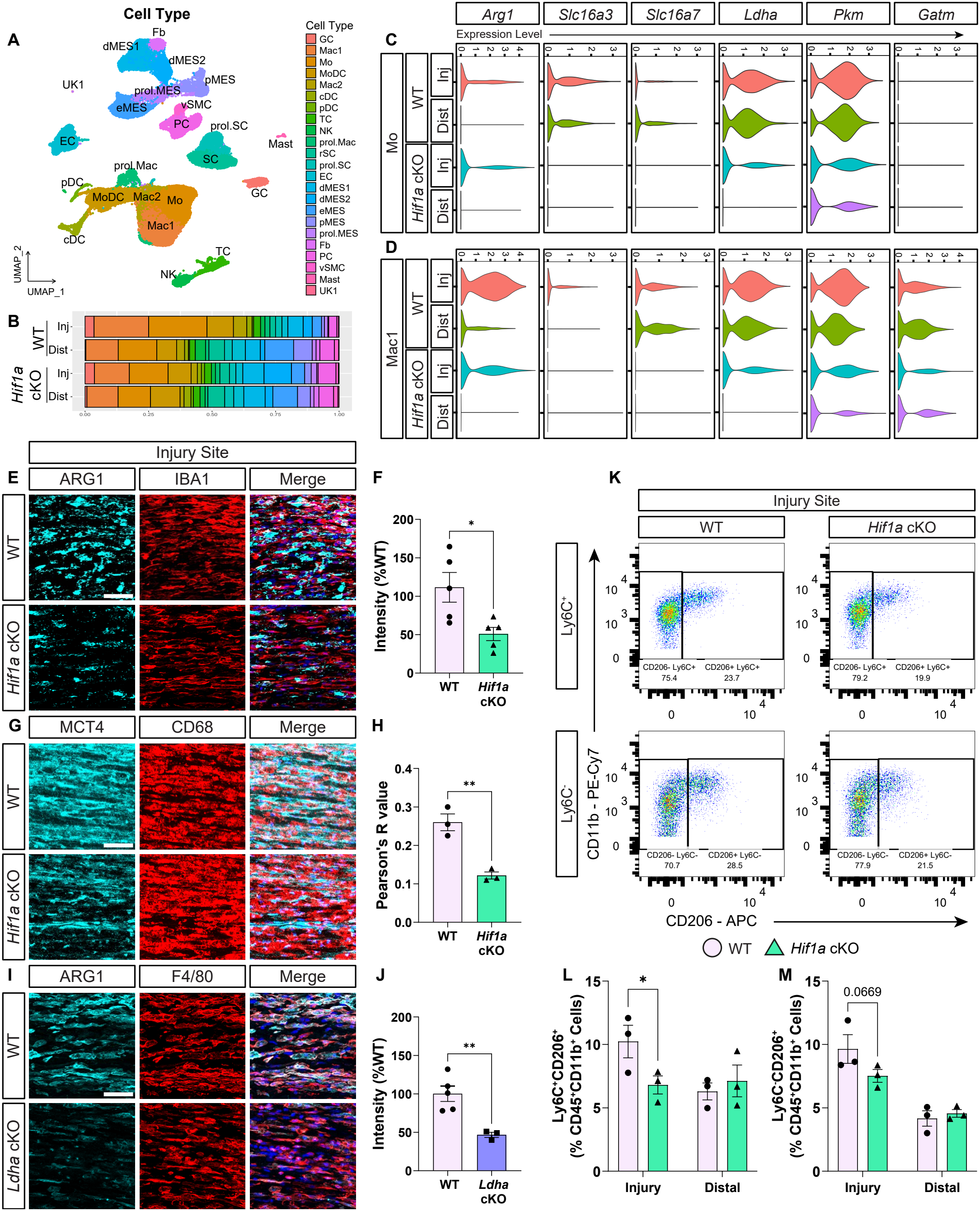
Myeloid *Hif1a* deletion alters macrophage metabolic gene expression and reduces *Arg1* expression after sciatic nerve injury. (**A**) UMAP plot of integrated scRNA-seq datasets from WT and *Hif1a* cKO 3dpc sciatic nerves at the injury site (Inj) and distal nerves (Dist). (**B**) Proportion of recovered cells assigned to each cell type per condition, normalized to total cells; n=2 biological replicates per condition. (**C, D**) Myeloid *Hif1a* regulated genes in (C) Monocytes (Mo) and (D) Macrophages (Mac). Violin plots showing log-normalized expression at injury-side and distal-nerve populations of WT and cKO mice. (**E, G**) Sciatic nerves of WT and *Hif1a* cKO mice at 3 dpc, immunostained for ARG1 and IBA1 (E), and MCT4 and CD68 (G). Scale bars, 50µm. (**F**) Quantification of ARG1 fluorescence-intensity per FOV in *Hif1a* cKO nerves shown in (E) relative to WT. Data are mean ±SEM; Student’s t-test, n=5 mice/genotype. (**H**) Quantification of MCT4 colocalization with CD68 per FOV in WT and *Hif1a* cKO nerves shown in (G) expressed as Pearson’s r. Data are mean ±SEM; Student’s t-test, n=3 mice per genotype. (**I**) Representative longitudinal sciatic nerve injury site sections of WT and *Ldha* cKO mice at 3 dpc immunostained for ARG1 and F4/80. Scale bar, 50µm. (**J**) Quantification of ARG1 fluorescence intensity per FOV in *Ldha* cKO nerves relative to WT. Data are mean ±SEM; Student’s t-test, n=3-5 mice/genotype. (**K**) Flow cytometry dot plots of 3 dpc sciatic nerve injury sites from WT and *Hif1a* cKO mice gated for single, live CD45^+^CD11b^+^Ly6G^-^ cells. Gates show the fraction of maturing (Ly6C^+^) and mature (Ly6C^-^) macrophages expressing CD206. (**L, M**) Quantification of CD206^+^Ly6C^+^ (L) and Ly6C^-^ macrophages (M) as a percentage of CD45^+^CD11b^+^ cells. Data are mean ±SEM; Two-way ANOVA with Benjamini-Yekutieli correction; n=3 biological replicates per genotype. For all statistical analyses: *P < 0.05; **P < 0.01.

To assess whether the sampled nerve segments retained the expected regional differences, we examined *Arg1* expression, which is enriched in monocytes (Mo) and macrophages (Mac) at the injury site compared with the distal nerve (*15*). In WT mice, more *Arg1*+ Mo and Mac are present at the injury site than in distal nerve of 3dpc WT mice (**Figure 7C**, **7D**). Consistent with findings of LPS-treated BMDMs, scRNA-seq of injured *Hif1a* cKO nerves revealed reduced *Arg1* expression in Mac (**Figure 7D**). Importantly, expression of gene products associated with glucose uptake, glucose metabolization to lactate, and lactate export were also reduced in Mo of injured nerves of *Hif1a* cKO mice, both at the nerve injury site and in the distal nerve (**Figure 7C**). Prominently downregulated genes include *Slc16a3* (MCT4), *Slc16a7* (MCT2), *Pkm*, (pyruvate kinase M), and *Ldha*. A similar reduction in gene expression was observed in macrophages (Mac) at the nerve injury site and distal nerve. In addition, *Gatm* (glycine amidinotransferase), a mitochondrial enzyme that initiates creatine biosynthesis was reduced (**Figure 7D**).

The reduction in *Arg1*+ Mac at 3dpc, observed by scRNA-seq, was independently validated by anti-ARG1 and anti-Iba1 double-IF labeling of sciatic nerve sections (**Figure 7E**). Compared to parallel processed WT nerve, there was a 50± 9% reduction in ARG1^+^ macrophages at the injury site of *Hif1a* cKO mice (**Figure 7F; Suppl. Figure 8A**). For an independent assessment of *Hif1a* regulated *Arg1* expression, we crossed *Hif1a* cKO mice with Arginase1-YFP reporter (*Arg1^YFP/YFP^*, henceforth YARG mice) expressing YFP under the control of the arginase-1 promoter. While YFP labeling was strongly enriched at the nerve crush site in *WT;YARG* mice, YFP labeling was significantly reduced at the injury site of *Hif1a* cKO;*YARG* mice (**Suppl. Figure 7A, B)**. For an independent validation of *Hif1a-*regulated expression of *Slc16a3*/MCT4 in injured nerve macrophages, we carried out double staining with anti-MCT4 and anti-CD68 at 3dpc and found a significant reduction in MCT4+ macrophages at the nerve injury site (**Figure 7G, H**).

Stromal cells are prominently featured in the injured nerve and include epineurial fibroblasts (Fb), differentiating mesenchymal cells (dMES), perineurial (p)MES, and endoneurial (e)MES. Other cell types readily detected by scRNA-seq include repair Schwann cells (rSC), proliferating (prol.)SC, endothelial cells (EC), pericytes (PC), and vascular smooth muscle cells (vSMC) (**Figure 7A**). KEGG pathway analysis of top DEGs between WT and *Hif1a* cKO stromal cells, ECs, and SCs at the 3dpc injury site revealed genotype-dependent differences (**Suppl. Figure 7C-J**). In mutant nerves, dMES and Fb showed significant upregulation of *oxidative phosphorylation* (dMES, FDR = 3.2E-7 and Fb, FDR = 3.2E-4) and *thermogenesis* (dMES, FDR = 3.2E-7 and Fb, FDR = 1.6E-3) (**Suppl. Figure 7C, E**). In contrast, pathways associated with *viral response* (dMES, FDR = 2.8E-2)*, bacterial response* (Prol. SC, FDR = 3.6E-3), and *chemokine signaling* (Prol. SC, FDR = 2.2E-4) were downregulated in these cell populations (**Suppl. Figure 7D, F**).

In distal nerve, dMES, Fb, and SC from *Hif1a* cKO mice similarly showed elevated *oxidative phosphorylation* (dMES, FDR = 1.6E-2; Fb, FDR = 2.5E-5; SC, FDR = 5.0E-7), *thermogenesis* (dMES, FDR = 3.9E-2; Fb, FDR = 7.9E-5; SC, FDR = 1.2E-6)*, diabetic cardiomyopathy* (dMES, FDR = 3.9E-2; Fb, FDR = 7.9E-5; SC, FDR = 7.9E-7)*, and carcinogenesis* related pathways (dMES, FDR = 1.6E-2; Fb, FDR = 7.9E-5; SC, FDR = 7.7E-6) (**Suppl. Figure 7H-J**). More modest genotype-dependent changes were observed in pMES and eMES. Specifically, pMES in the distal nerve showed downregulation of *focal adhesion pathways* (FDR = 2.8E-2) whereas eMES at the injury site upregulated *nucleotide excision repair* (FDR = 1.3E-3), *DNA replication* (FDR = 3.9E-2), and *RNA polymerase* (FDR = 3.9E-2), indicative of a cellular stress response(*46, 47*), while eMES cells in the distal nerve showed little change.

To independently validate regulation of pathways identified by KEGG analysis of scRNA-seq datasets, we focused on gene products associated with OxPHOS. Analysis of the nerve injury site of WT and *Hif1a* cKO mice showed increased expression of nuclear-encoded genes involved in OxPHOS, including *Atp5e, Ndufb1,* and *Atp5mg* in mutants (**Suppl. Figure 7K**). However, *Cox17* and *Cox7c,* which are subunits of the ETC complex IV, were not significantly altered among genotypes (**Suppl. Figure 7K**). *Slc16a3* expression was used as positive control for genotype-specific changes.

Together, these findings suggest that, compared with injured WT nerves, *Hif1a* cKO nerves exhibit reduced glycolytic activity and elevated oxidative metabolism. Importantly, non-myeloid cells, including stromal cells and SC undergo transcriptional changes consistent with metabolic compensation at both the injury site and in the distal nerve. These results suggest a non-cell autonomous metabolic reprogramming response whereby non-myeloid cells attempt to offset metabolic deficits caused by loss of myeloid *Hif1a*.

Together, these findings reveal genotype-dependent alterations in metabolic gene expression in both myeloid and non-myeloid populations following sciatic nerve injury. Specifically, stromal cells and Schwann cells from *Hif1a* cKO nerves exhibit increased expression of genes associated with OxPHOS, suggesting that loss of myeloid *Hif1a* is accompanied by broader changes in the metabolic transcriptional landscape of injured peripheral nerve tissue. These findings raise the possibility that altered myeloid metabolism influences metabolic states in neighboring non-myeloid cells.

### Myeloid *Ldha* deletion reduces ARG1 labeling and modestly delays sensory axon regeneration

Because HIF1α has pleiotropic functions beyond regulation of glycolytic gene expression and lactate production (*48*), and because lactate has been implicated in ARG1 induction in macrophages within tumor microenvironments (*49*), we investigated whether reduced lactate production contributes to delayed PNS axon regeneration. We generated *Ldha^flox/flox^;LysM-cre* conditional knockout (*Ldha* cKO) mice to investigate whether myeloid *Ldha* deficiency mimics the changes observed in injured *Hif1a* cKO mice.

We subjected *Ldha* cKO mice to SNC and prepared longitudinal sciatic nerve sections to assess appearance of anti-ARG1 immunoreactive macrophages (**Figure 6I, J; Suppl. Figure 7L**). Similar to *Hif1a* cKO mice (**Figure 7F**), injured *Ldha* cKO mice showed significant reduction in ARG1+ macrophages. Because lactate has been shown to promote axon outgrowth of injured DRG and CNS neurons (*50–53*), we asked whether *Ldha* cKO mice also exhibit delayed regeneration similar to *Hif1a* cKO mice. At 3dpc, axon regeneration in *Ldha* cKO mice was comparable to WT controls near the injury site. However, axon regeneration was reduced at a location 3–4 mm distal to the crush site (**Suppl. Figure 7M**). This shows that while myeloid *Hif1a* and *Ldha* deficiency both reduced the abundance of ARG1^+^ Mac, *Ldha* deficiency results in a more modest regeneration phenotype. These findings suggest that myeloid *Hif1a* promotes PNS axon regeneration through mechanisms beyond lactate production or induction of ARG1 in macrophages.

### Loss of *Ldha* has a more restricted impact on metabolic and transcriptional programs than loss of *Hif1a* in activated BMDMs

To further investigate differences between *Hif1a*- and *Ldha*-deficient myeloid cells, we performed bulk RNA-seq of *Ldha*-deficient BMDMs ±LPS (48h) and compared transcriptional responses to *Hif1a*-deficient BMDMs ±LPS (48h). Compared with WT BMDMs +LPS, *Ldha*-deficient BMDMs +LPS exhibited significantly reduced expression of *Ldha*, *Arg1*, and *Bnip3*, along with changes in several genes associated with inflammatory signaling and macrophage activation (**Suppl. Figure 7N**). KEGG pathway enrichment analysis of the top 100 LPS-induced genes in *Ldha*-deficient BMDMs revealed enrichment of *TNF signaling*, *amino acid biosynthesis*, *NF-κB signaling*, and *several infection-associated pathways* (**Suppl. Figure 7O**), indicating that substantial inflammatory transcriptional responses to LPS are retained in the Ldha deficient BMDMs.

To determine whether the transcriptional consequences of HIF1α deficiency extend beyond LDHA dependent glycolytic metabolism, we directly compared gene expression profiles of *Hif1a* cKO and *Ldha* cKO BMDMs. At baseline (-LPS), the two genotypes exhibited relatively modest transcriptional differences, with genes expressed at higher levels in *Hif1a* cKO BMDMs showing *enrichment of lysosome biogenesis*, *choline metabolism, thyroid hormone signaling,* and *phospholipase D signaling* (**Suppl. Figure 7P**). Following LPS stimulation, however, KEGG pathway analysis of genes expressed at lower levels in *Hif1a* cKO BMDMs relative to *Ldha* cKO BMDMs revealed pronounced enrichment of *glycolysis/gluconeogenesis, carbon metabolism, amino acid biosynthesis, HIF-1 signaling,* and *pentose phosphate pathway* (**Suppl. Figure 7Q**). These findings indicate that HIF1α deficiency is associated with more extensive alterations in metabolic gene expression than LDHA deficiency alone.

Together, these results suggest that HIF1α regulates a broader metabolic transcriptional program in activated macrophages that is not fully dependent on LDHA mediated pyruvate-to-lactate conversion. The more pronounced disruption of glycolytic and associated metabolic pathways in *Hif1a* deficient BMDMs may contribute to the greater impairment of peripheral nerve regeneration observed following myeloid *Hif1a* deletion compared with myeloid *Ldha* deletion.

### Myeloid *Hif1a* deficiency alters macrophage state transitions in the injured PNS

To determine whether myeloid *Hif1a* deficiency affects macrophage states in the injured PNS, we assessed CD206 expression, a marker associated with macrophage polarization toward a resolving phenotype. Flow cytometric analysis of 3dpc nerve tissue revealed no significant differences between WT and *Hif1a* cKO mice in the total number of monocytes/macrophages (Mo/Mac) or in the relative abundance of immature (Ly6C^hi^), maturing (Ly6C⁺), and mature (Ly6C^-^) macrophages (**Figure 4N-P**). However, comparative analysis of WT and *Hif1a* cKO nerves at 3dpc revealed a modest reduction in CD206-labeled maturing macrophages (Ly6C⁺CD206⁺) at the injury site, but not in the distal nerve (**Figure 7K, L**). No location-dependent differences between genotypes were observed for mature CD206-labeled macrophages (Ly6C⁻CD206⁺) relative to total myeloid cells (CD45⁺CD11b⁺) (**Figure 7K, M**). Collectively, these findings suggest that myeloid *Hif1a* deficiency reduces the macrophage population associated with a resolving phenotype.

### Pharmacological stabilization of HIF promotes PNS regeneration

Having established that myeloid *Hif1a* deficiency alters cellular metabolism, macrophage state, and PNS regeneration, we next asked whether pharmacological stabilization of HIF1α promotes macrophages to acquire a resolving state and enhances axon regeneration. WT and *Hif1a* cKO BMDMs were treated with Roxadustat (Roxa), a prolyl hydroxylase inhibitor that stabilizes HIF1α by reducing its hydroxylation and subsequent von Hippel–Lindau-dependent ubiquitination and degradation(*54*). In WT BMDMs +LPS, Roxa markedly increased ARG1 expression compared with LPS treatment alone. In contrast, Roxa did not increase ARG1 expression in *Hif1a* cKO BMDMs +LPS, providing further evidence that HIF1α promotes ARG1 expression (**Suppl. Figure 8A**).

Consistent with findings *in vitro*, Roxa treatment increased ARG1 expression in the injured sciatic nerve *in vivo*, as assessed by analysis of *ARG1-YFP* (YARG^+^) macrophages (**Suppl. Figure 8B, C)** and anti-ARG1 staining of nerve sections (**Suppl. Figure 8D, E**). Of note, Roxa treatment did not alter the number of F4/80⁺ macrophages at the injury site (**Suppl. Figure 8F, G**), suggesting that the increased ARG1 signal was not due to an overall increase in macrophages. The increase in ARG1⁺ macrophages was accompanied by increased anti-CD206 labeling, consistent with a shift toward an anti-inflammatory phenotype (**Suppl. Figure 8H, I**). In *Hif1a* cKO mice, Roxa only produced a modest increase in ARG1 labeling at the injury site (**Suppl. Figure 8D, E**).

To determine whether Roxa-mediated HIF1α stabilization promotes axon regeneration, we assessed sensory axon growth following SNC (**Figure 8A**). At 3dpc, Roxa-treated WT mice exhibited greater sensory axon regeneration than vehicle controls, as quantified by the mean fluorescence intensity of SCG10⁺ axons (**Figure 8B, C**). In contrast, Roxa failed to enhance axon regeneration in *Hif1a* cKO mice (**Figure 8B, C**), indicating that myeloid HIF1α is required for the pro-regenerative effect of Roxa.

**Figure 8.**
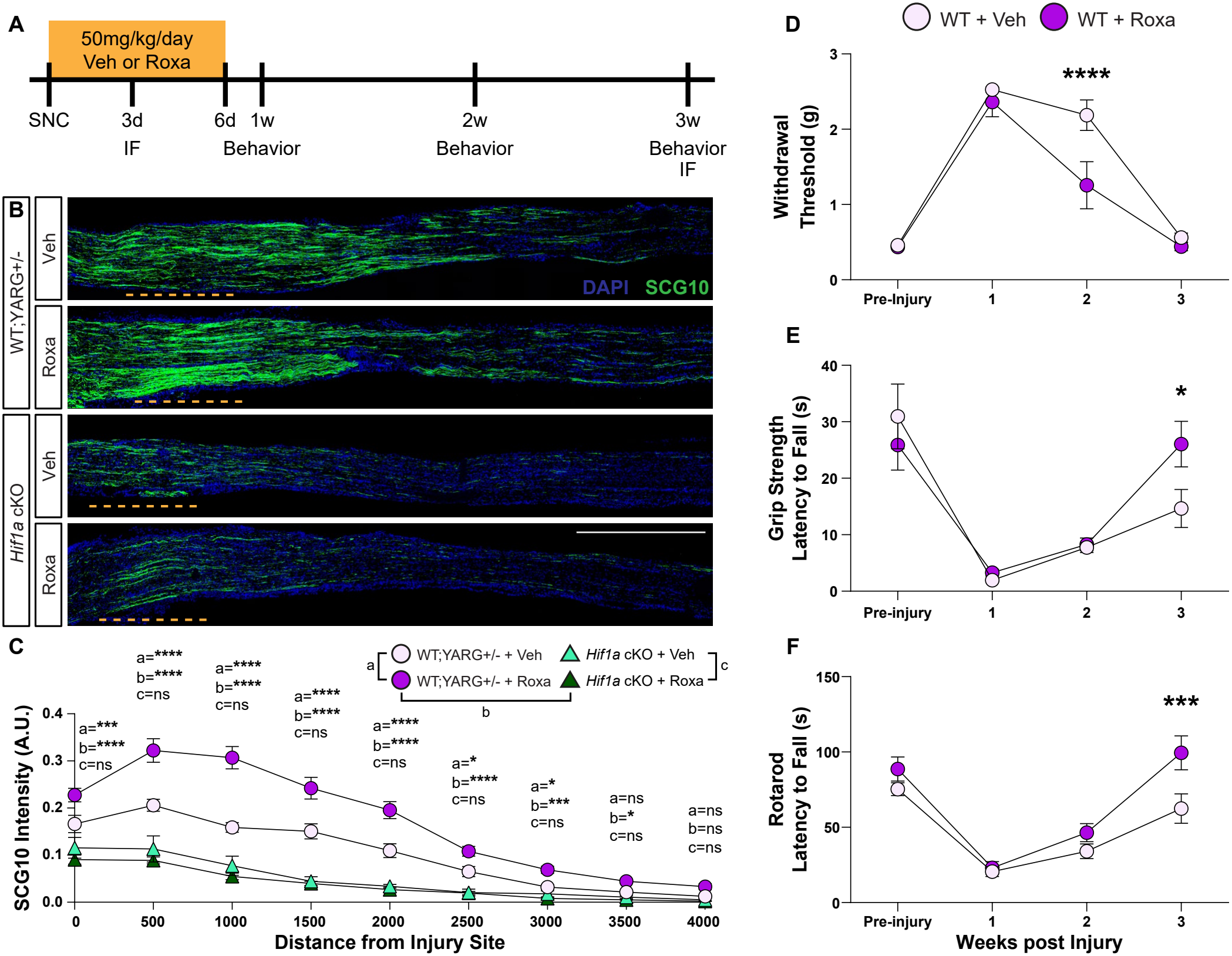
Pharmacological HIF stabilization enhances peripheral nerve regeneration and functional recovery. (**A**) Experimental timeline detailing the sciatic nerve crush injury (SNC), i.p. Roxadustat (Roxa) dosing regimen, behavioral assessment, and tissue harvest for immunofluorescent (IF) labeling. (**B**) Representative longitudinal sciatic nerve sections of *WT;YARG+/-* and *Hif1a* cKO mice treated with vehicle (Veh) or Roxa, immunostained for SCG10 (green), and DAPI (nuclei; blue). The yellow dotted lines marks the injury site; distal is to the right. Scale bar, 1,000 μm. (**C**) Quantification of SCG10 fluorescence intensity in (B) at 500 µm intervals starting at the injury site (proximal side of the dotted line) extending distally to 4,000 µm. Data are means ±SEM; two-way ANOVA with Benjamini-Yekutieli correction, n=3-6 mice per genotype. Letters indicate comparisons: **a**, *WT;YARG+/-* + Veh and *WT;YARG+/-* + Roxa; **b**, *WT;YARG+/-* + Roxa and *Hif1a* cKO + Roxa; **c**, *Hif1a* cKO + Veh and *Hif1a* cKO + Roxa. (**D**) Hind paw mechanical withdrawal thresholds using von Frey filaments before injury and weekly for 3 weeks after sciatic nerve crush in vehicle (pink) and Roxa (purple) treated WT mice. Data shown as mean ± SEM; significance assessed by two-way ANOVA with Benjamini-Yekutieli correction, n=8-10 mice. (**E, F**) Functional studies include inverted wire hanging test assessing muscular strength, quantified as latency to fall, and (E) rotarod performance, quantified as latency to fall (F), prior to injury and weekly for 3 weeks after sciatic nerve crush in vehicle (pink) and Roxa (purple) treated WT mice. Data shown as mean ± SEM; two-way ANOVA with Benjamini-Yekutieli correction, n=8-10 mice per genotype. For all statistical analyses: *P < 0.05; ***P < 0.001; ****P < 0.0001; ns, not significant.

Next, we investigated whether Roxa treatment improves functional recovery following SNC. Treatment was initiated at the time of injury and continued for 6 days, and hindlimb function was assessed weekly for 3 weeks (**Figure 8A**). At 7dpc, both Roxa and vehicle treated mice exhibited a complete loss of hindpaw mechanosensation, assessed with the von Frey test (**Figure 8D**). At 14dpc, however, mechanosensory recovery was significantly greater in Roxa treated mice than in vehicle controls. At 21dpc, mechanosensation had fully recovered in both groups (**Figure 8D**). Moreover, Roxa treated mice exhibited improved performance in the inverted wire-hanging test, as assessed by latency to fall (**Figure 8E**). Similarly, recovery of rotarod performance was faster in Roxa treated mice compared to vehicle controls (**Figure 8F**). Together, these findings indicate that transient pharmacological stabilization of HIF1α enhances sensory axon regeneration and accelerates functional recovery following peripheral nerve injury.

## Discussion

Our study identifies myeloid HIF1α as an important regulator of metabolic programs activated by nerve injury and timely regeneration of peripheral nerves. Myeloid HIF1α is dispensable for PNS development, baseline nerve architecture in adulthood, and immune cell recruitment and accumulation in injured peripheral nerves. Loss of function studies show that myeloid *Hif1a* is required for timely regeneration of sensory and motor axons, target reinnervation in skin and neuromuscular junctions, and hindlimb function. Notably, the regenerative defects in mutants are transient and do not result in lasting alterations in nerve fiber morphology or hindlimb function. These findings suggest that myeloid *Hif1a* influences the kinetics of repair rather than the ultimate regenerative capacity of the injured murine PNS. Importantly, transient pharmacological stabilization of HIF accelerates axon regeneration and recovery of hindlimb function following sciatic nerve injury, highlighting the therapeutic potential of enhancing HIF signaling to promote peripheral nerve repair.

Multiple lines of evidence indicate that loss of myeloid *Hif1a* blunts the metabolic rewiring typically associated with inflammatory activation. In cultured WT BMDMs, LPS induces high glycolytic activity with lactate overflow, PPP activation, together with increased arginine consumption and citrulline accumulation. This immunometabolic profile can lead to induction of pro-inflammatory mediators and is mirrored in injured sciatic nerve myeloid cells. In cultured *Hif1a* deficient BMDMs, LPS fails to elicit this glycolytic burst. As a result, glycolytic intermediates, PPP metabolites, and lactate increase only modestly, *cis*-aconitate and succinate do not expand, and citrate and malate instead accumulate, consistent with reduced inflammatory remodeling of the TCA cycle. Extracellular metabolite profiles further support a shift toward oxidative metabolism with limited metabolite export. Together, these findings identify myeloid *Hif1a* as an important regulator of the metabolic reprogramming that accompanies inflammatory activation after PNS injury. Because several HIF1α regulated metabolic products can be released into the extracellular milieu, these changes may also influence the injured nerve microenvironment in non-cell-autonomous manner.

Flow cytometry and immunostaining of nerve sections demonstrate that *Hif1a* deficiency does not block macrophage accumulation in the injured nerve but reduces expression of glycolytic and lactate export genes and reduces the abundance of ARG1^+^ and CD206^+^ macrophages. Because intracellular lactate has been shown to promote histone lactylation in myeloid cells (*55*) and has been linked to *Arg1* induction (*49*), we generated myeloid cell specific *Ldha* cKO mice to explore the role of lactate. Injured *Ldha* cKO mice phenocopied the reduction in ARG1^+^ macrophages observed in *Hif1a* cKO nerves and *Ldha* deficient BMDMs exhibited reduced *Arg1* induction after LPS treatment.

These results are consistent with a model in which HIF1α driven glycolysis and lactate production contribute to *Arg1* expression, potentially through mechanisms that involve histone lactylation at the *Arg1* locus (*56–58*). However, whether this mechanism operates in injured nerve macrophages remains to be established. The more modest reduction in ARG1 expression in injured nerves compared to cultured BMDMs may reflect metabolic contributions from neighboring cells, including Schwann and stromal cells. Lactate production and transport by non-myeloid cells could partially compensate for reduced myeloid derived lactate, although this possibility requires further testing. In support of this idea, lactate export via MCT1/4 transporters (*7, 59, 60*) and glycolytic reprogramming occur not only in macrophages but also in stromal cells (MES and Fb) and repair SC in the injured PNS (*61*). Lactate has been shown to enhance neurite outgrowth of primary DRG neurons (*50*), and lactate shuttling via monocarboxylate transporters (MCT1, MCT2, MCT4) contributes to peripheral nerve regeneration (*7, 59, 60, 62*). Thus, metabolic coupling between immune cells, SCs, stromal cells, and neurons is emerging as an additional mechanism of regeneration.

Because macrophage derived lactate has been implicated in promoting axon regeneration through neuronal MCT2 dependent activation of Akt and inhibition of GSK3β (*7*)(*51*). This prompted us to investigate whether reduced *Ldha* dependent lactate production contributes to the regenerative delays observed in *Hif1a* cKO mice. Although myeloid *Ldha* deficiency reduced ARG1 expression and delayed sensory axon regeneration, the regenerative phenotype was much less pronounced than in *Hif1a* cKO mice. This indicates that disruption of LDHA metabolism alone does not fully recapitulate the consequences of myeloid *Hif1a* deficiency.

Our direct comparison of LPS activated *Hif1a*- and *Ldha*-deficient BMDMs provides further mechanistic insights. Genes expressed at lower levels in *Hif1a* cKO BMDMs were strongly enriched for *glycolysis, HIF-1 signaling, carbon metabolism, amino acid biosynthesis,* and *the PPP*. These findings suggest that *Hif1a* coordinates a broader metabolic transcriptional program than *Ldha*. Of particular interest, the PPP generates NADPH and ribose-5-phosphate, which support cellular redox regulation and nucleotide biosynthesis. Recent work identified neuronal PPP metabolism as an important factor of axon regeneration following PNS injury (*63*). Although the contribution of macrophage PPP metabolism to peripheral nerve repair remains unknown, our findings suggest that HIF1α dependent metabolic functions beyond lactate production contribute to the more pronounced regenerative defects observed in *Hif1a* cKO mice. Defining the individual genes and metabolic pathways responsible for these differences will require additional functional studies.

Studies with Roxadustat treated mice further support a pro-regenerative role for myeloid HIF1α. Notably, Roxadustat administration was restricted to the early post-injury period, yet improvements in sensory and motor performance were observed beyond the treatment window. These findings suggest that transient enhancement of HIF signaling during the initial inflammatory response may be sufficient to accelerate peripheral nerve repair. During the early repair response, Roxadustat treatment increases ARG1 and CD206 in macrophages at the nerve injury site and accelerates axon regeneration in WT mice but fails to improve regeneration in *Hif1a* cKO mice. These findings indicate that myeloid HIF1α is required for the pro-regenerative effects of Roxadustat. Behavioral studies further suggest that the benefits of Roxadustat extend to functional recovery following sciatic nerve injury. Nevertheless, because systemic Roxadustat treatment is not cell-type specific, contributions from HIF1α dependent effects in non-myeloid cells such as neurons (*64*) or Schwann cells (*61, 65*) may also contribute to improved repair. Consistent with a beneficial role for prolyl hydroxylase inhibition in nerve repair, local delivery of Roxadustat from an electrospun nerve conduit has been reported to enhance vascularization and nerve repair following peripheral nerve gap injury (*66*). In the CNS, pharmacological inhibition of prolyl hydroxylases has also shown protective effects after injury. For example, adaptaquin reduced oxidative stress and neuronal injury following intracerebral hemorrhage, with mechanistic studies implicating suppression of the pro-death factor ATF4 (*67*). However, these findings do not establish that the protective effects of adaptaquin are mediated by HIF1α, underscoring the need to distinguish HIF-dependent effects from other consequences of prolyl hydroxylase inhibition.

Neuroinflammation is integral to nerve repair after crush or transection, yet the mechanisms that connect immune activation to regeneration remain incompletely defined. Macrophages promote formation of aligned regeneration tracks via Plexin B2 (*68*), regulate neuromuscular junction reinnervation via VEGF-A (*69*), and at the nerve injury site, macrophages respond to hypoxia by upregulation of VEGF to induce angiogenesis that enables SC migration and bridge formation after nerve transection (*24*). Immuno-engineered conduits further show that skewing macrophages toward a reparative phenotype enhances long-distance axon regeneration (*70*). Within axotomized DRGs, macrophages contribute to conditioning responses and upregulation of RAGs associated with neuron intrinsic growth programs via IL6, TLR2, CCL2/CCR2, and CSF1 dependent pathways (*12, 71, 72*). While numerous studies have touted the importance of macrophages in PNS repair, not all studies support an absolute requirement for macrophages in axon regeneration (*73*). Notably, other myeloid cell populations have been implicated, suggesting some degree of functional redundancy. For example, neutrophils support repair by clearing myelin debris (*14*), although excessive NET formation by neutrophils can hinder regeneration (*13*). Together, these studies highlight the diverse and context-dependent contributions of myeloid populations to PNS regeneration while leaving unresolved the relative roles of tissue-resident macrophages in axotomized DRGs and peripheral nerves versus recruited immune cells. Because our deletion strategy targets *Hif1a* broadly in innate immune cells, further studies will be required to identify the specific myeloid populations, anatomical compartments, and temporal windows in which HIF1α is most critical for repair.

In summary, we identify myeloid *Hif1a* as an important regulator of metabolic reprogramming and functional state transitions following PNS injury. *Hif1a* deficiency attenuates glycolytic reprogramming, alters inflammatory gene expression, and impairs the acquisition of ARG1^+^ macrophages following nerve injury. Direct comparison with myeloid *Ldha* deficiency reveals that *Hif1a* regulates a broader metabolic transcriptional program including glycolysis, carbon metabolism, and the PPP, providing a potential explanation for the more pronounced regenerative defects in *Hif1a* cKO mice. Furthermore, transient pharmacological stabilization of HIF promotes axon regeneration and accelerates functional recovery, highlighting the therapeutic potential of targeting HIF regulated immunometabolic pathways to improve peripheral nerve repair.

## Methods and Materials

### Animals and Genotyping

All animal procedures were approved by the Institutional Animal Care and Use Committee (IACUC under PRO00013080) and performed in accordance with guidelines established by the National Institutes of Health. Adult male and female mice (8–20-week-old) on a C57BL/6 background were used for all experiments. Transgenic mouse lines included, *LysM^Cre^* (Jackson labs stock # 004781), *Hif1a^flox/flox^* (Jackson labs stock # 007561), *Ldha^flox/flox^* (Jackson labs stock # 030112) and YARG (MGI:4453214)(*74*). Mice were housed under a 12 h light/dark cycle with food and water provided *ad libitum*.

For genotyping, ear biopsies were collected and genomic (g)DNA extracted by utilizing a commercial DNA extraction buffer (Lucigen QE09050). For PCR amplification, 1-5 μl of gDNA was mixed with 0.5 μl of 10 mM dNTP mix (Promega, C1141, Madison, WI), 10 μl of 25 mM MgCl_2_, 5 μl of 5X Green GoTaq Buffer (Promega, M791A), 0.2 μl of GoTaq DNA polymerase (Promega, M3005), 1 μl of each PCR primer stock (final concentration, 5 μM), and ddH_2_O was added to a total volume of 20 μl. The following PCR primers, purchased from *Integrated DNA Technologies*, were used (**Table 1**). PCR conditions were as follows: Hot start 94°C 3 minutes; DNA denaturing at 94°C 30 seconds; annealing 60°C 1 minute; extension 72°C 1 min, total cycles 34. Final extension for 6 min at 72°C. Primers used for genotyping are listed in **Suppl. Table 1**.

### Surgery and Dissections

Mice were deeply anesthetized with a mixture of ketamine (100 mg/kg) and xylazine (10 mg/kg) or with isoflurane (5% induction, 2–3% maintenance, SomnoSuite Kent Scientific). Buprenorphine (0.1 mg/kg) was given as an analgesic. For bilateral sciatic nerve surgery, thighs were shaved and disinfected with 70% ethanol and iodine (PDI Healthcare). A small incision was made on the skin, underlying muscles separated, and the sciatic nerve exposed. For sham operated mice, the nerve was exposed but not touched and the wound closed. For SNC, the nerve was crushed at mid-thigh level for 15 seconds, using fine forceps (Dumont #55, FST). Wounds were closed using 7mm reflex clips (Cell Point Scientific) and clips removed after 7d. Tissues were harvested for further analysis as indicated.

### Single Cell RNA Sequencing

Cells were harvested from sciatic nerves as previously described(*16*). Briefly, mice were perfused with ice-cold PNS to reduce contamination by circulating leukocytes, nerves harvested and places in ice-cold PBS containing actinomycin D (45 µM, Simag-Aldrich, A1410). Nerves were minced with fine scissors and incubated in 1 ml PBS supplemented with collagenase (4 mg/ml Worthington Biochemical, LS004176) and dispase (2 mg/ml, Sigma-Aldrich, D4693) and actinomycin D (45 µM) and incubated for 30 min at 37°C in a 15 ml conical tube. Nerves were triturated 20 times with a P1000 pipette every 10 min and gently agitated every 5 min. Nerves were rinsed in DMEM with 10% FBS, spun at 650 g for 5 min, the pellet resuspended and fractionated in a 30% isotonic Percoll gradient. Cells were collected and rinsed in Hanks balanced salt solution (Gibco, 1402592) supplemented with 0.04% BSA. Cells were counted and live/dead ratio determined using propidium iodide staining and a hemocytometer. For scRNA-seq, we used the 10X Genomics Next GEM Single Cell 3′ Reagent kit v3.1 (Dual Index). Barcoding and library preparation was performed following the manufacturer’s protocols. Briefly, to generate single-cell gel-bead-in-emulsion (GEMs) solution, approximately 10,000 cells, in a final volume of 43 µl, were loaded on a Next GEM Chip G (10X Genomics) and processed with the 10X Genomics Chromium Controller. Reverse transcription was performed as follows: 53°C for 45 min and 85°C for 5 min in a Veriti Therml Cycler (Applied Biosystems). First-strand cDNA was cleaned with DynaBeads MyOne SILANE (10X Genomics, 2000048). The amplified cDNA and final libraries were prepared and cleaned with SPRIselect Regent kit (Beckman Coulter, B23318). An aliquot of each library was used for quality control to determine DNA fragment size distribution and concentration using a bioanalyzer. Libraries were pooled for sequencing with a NovaSeq 6000 (Illumina) at an estimated depth of 50,000 reads per cell.

Cell Ranger v7.0.1 was used with the GRCm39 reference and GENCODE VM30 gene set; 40,977 cells were identified over the 6 samples. Further filtering, removing cells with fewer than 300 or more than 7,500 unique features, more than 5% mitochondrial content, and using the R package scDblFinder to remove duplicates, yielded 33,829 cells (9,375 for 2 KO Injury, 12,114 for 2 KO Distal, 5,956 WT Injury, and 6,384 for WT Injury). The mean features per cell were 1,957 for 2 KO Injury, 1,249 for 2 KO Distal, 3,349 WT Injury, and 3,348 for WT Injury Seurat v5.1.0 was used for downstream analysis. Cells were integrated with 3-day WT nerve samples previously described in (iSNAT), using Harmony v1.2.1. 25 principal components were used for both UMAP generation and shared nearest-neighbor graph construction, from which the Louvain algorithm with multilevel refinement and a resolution parameter of 0.6 was used to determine clusters. Seurat’s FindAllMarkers was used to determine the top 100 markers for each cluster which, through a combination of canonical marker identification and the PanglaoDB_Augmented_2021 cell type set through the EnrichR software (https://maayanlab.cloud/Enrichr/), cells were annotated. The identified cell clusters are as described: Granulocytes (GC), Macrophages (prol.Mac, Mac1, Mac2), Monocytes (Mo), Monocyte-derived Dendritic Cells (MoDC), conventional Dendritic Cells (cDC), plasmacytoid Dendritic Cells (pDC), T Cells (TC), Natural Killer Cells (NK), repair Schwann Cells (rSC), proliferating Schwann Cells (prol.SC), endothelial cells (EC), differentiating mesenchymal cells (dMES1, dMES2), endoneurial mesenchymal cells (eMES), perineurial Mesenchymal Cells (pMES), proliferating mesenchymal cells (prol.MES), fibroblasts (Fb), pericytes (PC), vascular smooth muscle Cells (vSMC), mast cells (Mast), and unknown (UK1).

### BMDM Cultures

Bone marrow was isolated from mouse femurs and tibias. To minimize contamination, fur and muscle tissue surrounding bones were carefully removed using scissors and ethanol-soaked Kim wipes. The cleaned bones were kept in sterile PBS on ice. In a biosafety hood, the bones were briefly dipped in 70% ethanol before being transferred to fresh PBS. The ends of each bone were cut as close to the edge as possible to maximize marrow recovery. Marrow was flushed out using a needle (22-gauge for femurs, 27-gauge for tibias) with sterile PBS, passed through a 70 µm filter to remove bone fragments, and collected into a fresh tube. The cells were centrifuged at 600 g for 5 min at 4°C, resuspended in bone marrow media (70% DMEM-10 (Gibco 11965092) + 30% L929-conditioned media), and plated onto 15 cm non-TC-treated plates. Fresh medium was added on days 2 and 4 to support macrophage differentiation.

On day 6, the culture medium was aspirated, cells rinsed with 1X PBS (at RT) and incubated with accutase (Innovative Cell Technologies, cat no AT104) for 5 min at 37°C, followed by enzyme neutralization with DMEM-10 (Gibco). The detached cells were centrifuged, resuspended in DMEM-10, and plated at a density of 1–2 million cells per well in a 6-well plate with 2 mL of media. On day 7, for wells that needed to be challenged with LPS (+LPS), DMEM-10 media was replaced with DMEM-10 containing 0.1mg/mL LPS (Stock 10 mg/mL, Lipopolysaccharides from Escherichia coli O111:B4 L2630). Control wells were treated with DMEM-10 as vehicle (-LPS). After 12, 24, and 48 hours of treatment, cells were collected for downstream analysis.

### Bulk RNA Sequencing

For DRGs, we harvested L3,4,5 ganglia from naïve WT and *Hif1a* cKO mice (n = 2 biological replicates, with 6 ganglia pooled from one mouse per replicate), and flash frozen in TRIzol. For BMDMs, respective media from the culture plates were removed, and TRIzol was poured onto the cells and incubated at RT for 10 mins to ensure lysis. TRIzol was collected and transferred to 1.5mL sterile Eppendorf tubes and flash frozen. The next day, all samples (DRGs or BMDMs) were thawed and processed using the Qiagen Qiashredder kit (cat no 79654). Post shredding, the samples were further processed through the Qiagen RNAeasy Lipid tissue mini kit (cat no 74804) to obtain RNA. An RNase free DNase 1 (Qiagen, 79254) digestion step was included in the workflow to obtain high-quality RNA. Libraries were prepared at the University of Michigan Advanced Genomics Core or the Geschwind lab at the University of California Los Angeles and sequenced over two lanes using NovaSeq 6000 (Illumina) with 150 bp paired end reads. Reads were trimmed using trim_galore v0.6.10 before alignment to GRCm39 reference and GENCODE VM30 gene set using the STAR v2.7.11b spliced read aligner. features were counted using the featureCounts function from the Rsubread package, excluding “MultiMappingReads”. Differentially expressed genes were identified using log2 counts per million and when sufficient replicates existed the limma package to calculate moderated *t-*statistics using the empirical Bayes approach (eBayes). All X and Y chromosome encoded genes were removed from final gene lists and before gene set enrichment analysis. The bulk RNA-seq datasets are available online in the Gene Expression Omnibus (GEO) database GSE315717. In the case of naïve DRGs bulk RNA sequencing post processing, some muscle contamination was observed and hence muscle related gene transcripts were excluded from the principal component analysis and subsequent DRG volcano plots. The muscle related gene transcript list can be found on the GEO submission.

For bulk RNAseq, differentially expressed genes (DEGs) were identified using log2 counts per million and when sufficient replicates existed the limma package to calculate moderated *t-*statistics using the limma-voom transformation and empirical Bayes approach (eBayes).

Volcano plots were generated with ggplot2, displaying log2 fold change against -log10(P-value) with top significantly upregulated/downregulated genes and selected genes of interest highlighted (Ensembl Ids that did not map to an mgi-symbol were left grey). P-values were generated from the limma-voom-ebayes technique mentioned in the methods. Vertical dashed lines at +/- 1 represents a 2-fold change (+/-log2 (2) = 1) and the horizontal dashed line at 2 represents a P-value of .01 (-log10(0.01) = 2).

For BMDM comparative analysis, the top 100 upregulated log_2FC > 0 and top 100 downregulated log_2FC < 0 differentially expressed genes (ranked by statistical significance) were mapped from gene symbols to Entrez IDs using bitr (org.Mm.eg.db). KEGG pathway over-representation analysis was performed against the mouse genome (mmu) using enrichKEGG in clusterProfiler. The top five enriched pathways per condition (ranked by Benjamini–Hochberg adjusted P-values) were visualized as horizontal bar plots of -log10{FDR} using ggplot2.

### qRT-PCR

Quantitative PCR (qPCR) was carried out in triplicate with SYBR Green Fluorescein Master Mix (Thermo Scientific Cat# 4364344) on a QuantStudio 3 real-time PCR system (Applied Biosystems Cat# A28567). The ΔΔCt method was used to determine the relative expression of specific mRNAs, which was normalized to *Rpl13a* mRNA levels. For neural tissues, mice were transcardially perfused with ice-cold PBS, sciatic nerve trunks from naive, sham operated and injured mice harvested and collected separately in RNase-free 1.5 ml Eppendorf tubes in 1 ml TRIzol solution (Thermo Fisher Cat# 15596026). Nerves were minced into small pieces with RNase-free spring scissors, homogenized using a pestle motor mixer (RPI, 299200), and frozen at –80°C overnight. In case of BMDMs, culture media was removed, and TRIzol was poured onto the cells and incubated at RT for 10 mins to ensure complete lysis. TRIzol was collected and stored in 1.5 mL sterile Eppendorf tubes and then stored at –80°C.

The next day, specimens were thawed, placed on ice, and 0.2 ml of chloroform was added to the TRIzol mix and shaken thoroughly for 5 min. Samples were centrifuged at 12,000 × *g*, 4°C for 15 min in a tabletop centrifuge. The aqueous phase was removed and placed in a new Eppendorf tube. Glycogen (2 µl) and isopropanol (0.5 ml) were added to the aqueous solution and mildly shaken with a shaker at 4°C for 10 min. Samples were centrifuged at 12,000 × *g* at 4°C for 10 min to precipitate total RNA. The supernatant was discarded, and the pellet resuspended in 1 ml 75% ethanol, vortexed briefly, and then centrifuged 4°C for 5 mins at 7500 × *g*. The supernatant was discarded, the pellet air dried and resuspended in 20 µl of RNase-free water. RNA yield was quantified with a nanodrop (Thermo Scientific, Nanodrop One), RNA aliquoted, and stored at – 80°C.

RNA was reverse transcribed into first-strand cDNA using the Invitrogen SuperScript III First-Strand Synthesis System kit (Cat# 18080051). Briefly, to 250 ng of total RNA, 1 µl of 50 µM oligo(dT)20 primer, 1 µl of 10 mM dNTP mix were added and the final volume adjusted to 10 µl using RNase-free water. The RNA mix was incubated at 65°C for 5 min and quickly placed on ice for at least 5 min. In a separate tube, a master mix was prepared containing 2 µl of 10× RT buffer, 4 µl of 25 mM MgCl_2_, and 2 µl of 0.1 M DTT. Next, 8 µl of the master mix was added to 10 µl of RNA mix with 1 µl of SuperScript III reverse transcriptase and 1 µl of RNaseOut enzyme. The reverse transcription reaction (final volume 20 µl) was carried out at 50°C for 50 min, followed by a 5 min incubation at 85°C for 5 min. RNase H (1 µl) was added to the first-strand cDNA and incubated at 37°C for 20 min. First-strand cDNA was quantified using a Nanodrop One and stored in aliquots at –20°C. The cDNA was diluted to 50 ng/µl and used for qPCR in a 96-well plate format. SYBR Green Fluorescein Master Mix 10 µl (Thermo Scientific Cat# 4364344), 0.4 µl of forward primer, 0.4 µl of reverse primer, first-strand cDNA (50 ng) was mixed, and the final volume adjured to 20 µl per well with MilliQ water. The plate was sealed, centrifuged at 2500 × *g* for 1 min, and then placed in QuantStudio 3 real-time PCR system (Applied Biosystems Cat# A28567) to run the qPCR. The protocol for running was as follows. Data was exported in Excel format and analyzed in Excel using the ΔΔCt method where the gene control was *Rpl13a* while the reference control was the sciatic nerve in naïve condition. Primers used for qPCR are listed in **Suppl. Table 2**.

### Immunofluorescence Staining

Animals were deeply anesthetized with a mixture of ketamine/xylazine (25 mg/ml ketamine and 2.5 mg/ml xylazine in PBS) and perfused trans-cardially with ice-cold PBS for 5 min, followed by ice-cold 4% paraformaldehyde in PBS (4%PFA/PBS) for 5 min. Sciatic nerves, DRGs, EDL muscle, and hind feet were harvested and post fixed for 2–4 hours in 4%PFA/PBS. Tissues were transferred to 30% sucrose in PBS incubated at 4°C for at least 24 hours, embedded in OCT (Tissue-Tek, 4583) and frozen on crushed dry ice.

<u>Nerves and DRGs</u> were serially sectioned axially or longitudinally at 14 μm thickness at −20°C, using a Leica CM 3050S Cryostat. Sections were mounted onto Superfrost Plus (Fisherbrand, 12-550-15) or Superfrost Plus Gold (Fisherbrand, 15-188-48), microscope slides, air dried overnight and stored at −20°C. Sections were warmed to RT, rinsed twice in 1X PBS for 5 minutes each and permeabilized in 0.3% triton-x-100/PBS for 10 minutes. For blocking of nonspecific labeling, sections were incubated in 5% donkey serum (EMD Millipore, S30) in 0.1% Triton-x-100/PBS for 1 hour. For staining the following primary antibodies were used: rabbit α-STMN2/SCG10 (Novus Biologicals, NBP149461, 1:2000), α-STMN2/SCG10 (Thermo Fisher Scientific, 720178, 1:1000); rat α-F4/80 (Thermo Fisher Scientific ma1–91124, 1:500), α-CD68 (Thermo Fisher Scientific: 14-0681-82, 1:500), α-Iba1 (Wako Chemicals, 019–19741, 1:500), rat α-MBP (Millipore, MAB386, 1:500), rabbit α-NFM (Sigma, AB1987, 1:500), rabbit TuJ1/b-Tubulin-III (abcam, ab18207, 1:1000), rabbit PGP9.5 (Invitrogen, PA5-29012, 1:500), goat α-ARG1 (abcam, AB60176, 1:500)

<u>IENF – hind paws</u> were further dissected to separate the ventral palmoplantar skin from the rest of the foot, and then lateral ventral palmoplantar was further dissected out (to only include foot pads 3, 4, 5) and serially sectioned at 30 μm thickness at −20°C, using a Leica CM 3050S Cryostat. Sections were preserved in 1xPBS, permeabilized in 0.3% triton-x-100/PBS for 10 minutes, blocked with 5% donkey serum (EMD Millipore, S30) in 0.1% Triton-x-100/PBS for 1 hour and then stained with: rabbit PGP9.5 (Invitrogen, PA5-29012, 1:500), chicken α-K14 (Biolegend, 906004, 1:500)

<u>NMJs -</u> animals were perfused with 1X PBS and 4% PFA as described above, hindlimbs amputated, and post-fixed in 4% PFA/PBS for 20 min. EDL muscles were then harvested and stored in 0.025% Triton-x-100/PBS. For whole-mount staining, EDL muscles were teased using forceps to make smaller sized fibers. Teased muscle fibers were then rinsed once in 1X PBS for 5–10 minutes and incubated in blocking buffer (1% BSA, 5% donkey serum in 0.1% Triton-x-100/PBS) for 1 hour. Muscles were then incubated in primary antibodies diluted in blocking buffer, including mouse anti-beta-Tubulin III (1:200, Sigma, T8578) and chicken anti-neuofilament H (1:1000, Aves Lab NFH) for labeling of nerve fibers, rabbit anti-Synapsin (1:200, Cell Signaling, 5297s) for pre-synaptic terminals, overnight at 4°C while rotating. The next day, muscles were rinsed three times with 0.1% Triton-x-100/PBS, 30 minutes each and incubated with respective secondary antibodies for 2 hours at RT. During the last 15–20 min of incubation, α-Bungarotoxin 555 (Biotium, 0018) was added to samples at 1:75. Longer incubation with α-Bungarotoxin 555 results in muscle fiber staining and high background. Muscles were then rinsed twice with 0.1% Triton-x-100/PBS, 30 minutes each and once with 1X PBS for 30 minutes. Stained muscles were mounted on slides and flattened using coverslips and imaged with a scanning Leica SP5 confocal microscope. Each selected field of view (FOV) was imaged at 20x magnification, at 2 μm per Z step up to 30μm.

For quantification of regenerated sensory axons, sciatic nerve SCG10+ axons at 3dpc were quantified by two independent methods: 1) counted by two investigators blinded to genotype and 2) via an automated MFI quantification R code. PGP9.5+ IENF axons were counted by two investigators blinded to genotype. NMJ reinnervation based on synapsin signal was quantified using this R based code and MFI per FOV analysis was conducted utilizing ImageJ FIJI software. A score of 0 was given for fully denervated NMJs, and a score of 5 was given for complete reinnervation, as described previously (39). DRGs/FOV were counted utilizing the ImageJ FIJI software.

### Western Blotting

Sciatic nerves were dissected and lysed in radioimmunoprecipitation assay (RIPA) buffer (150 mM NaCl, 50 mM TrisHCl, 1% NP-40, 3.5 mM sodium dodecyl sulfate, 12 mM sodium deoxycholate, pH 8.0) supplemented with 50 mM β-glycerophosphate (Sigma-Aldrich G9422–100G), 1 mM Na_3_VO_4_ (Sigma-Aldrich S6508–10G), and 1:100 protease inhibitor cocktail (Sigma-Aldrich P8340–5ML). For BMDMs, media from the culture plates was removed, rinsed once with 1X sterile PBS, and RIPA buffer supplemented with 50 mM β-glycerophosphate, 1 mM Na_3_VO_4_ and 1:100 protease inhibitor cocktail was placed in the culture plates and incubated at RT for 10 mins before aspirating the buffer and placing in a sterile 1.5mL Eppendorf.

Nerves or BMDM samples were kept on ice, briefly homogenized with a pestle motor mixer (RPI 299200) and subjected to sonication (Fisher Scientific Sonic Dismembrator Model 500) at 70% amplitude for 3 sec. Lysates were centrifuged at 15,000 rpm at 4°C for 10 minutes (Eppendorf 5424R), supernatant transferred to a new tube, and protein concentration measured with a *DC* Protein Assay Kit (Bio-Rad 5000111) using a photospectrometer at 750 nm (Molecular Devices SpectraMax M5e). Samples (10–20 μg total protein) were diluted with 2x Laemmli sample buffer (Bio-Rad 1610737) containing 5% β-mercaptoethanol (EMD Millipore 6010), boiled for 10 minutes at 100°C, and stored at −80°C for analysis. For SDS-PAGE, equal amounts of total protein were loaded for separation in a 4–20% gel. Proteins were transferred onto PVDF membrane (EMD Millipore IPVH00010) by utilizing the BIORAD Trans-blot Turbo (BIORAD, 1704150) by first running the system at 2.5A, 25V for 15 mins and then at 1.3A, 25V for 7 mins. Post transfer, membranes were briefly washed with milliQ water and stained with ponceau stain (Thermofisher, P7170-1L) to visualize total protein. Then, membranes were blocked in 2% BSA (Fisher Scientific BP1600) prepared in 1x TBS-T (TBS pH 7.4, containing 0.1% Tween-20) for 1 hour at RT, and probed overnight at 4°C with the following primary antibodies depending on sample type (BMDM or nerve) diluted in 1x TBS-T with 2% BSA (Fisher Scientific BP1600): goat anti-ARG1 (Abcam, AB60176, 1:500), rabbit anti-CD11b (Abcam, AB133357, 1:500), rabbit anti-α-STMN2/SCG10 (Novus Biologicals, NBP149461, 1:2000), rabbit anti-ERK1/2 (Cell Signaling Technology, 4695, 1:2000). In some occasions, Westen blot membranes were stiped to remove antibodies and then re-probed with different primary antibody.

Horseradish peroxidase (HRP)-conjugated secondary IgGs were obtained from EMD Millipore with the following catalog numbers: AP136P (α-rat), AP182P (α-rabbit), AP106P (α-goat). α-chicken HRP-conjugated secondary Ig antibody was obtained from Aves Lab (H-1004). All HRP-conjugated secondary antibodies were used at 1:2000 dilution in 2% BSA in 1x TBS-T, and the HRP signal was developed with chemiluminescent substrates from Thermo-Fisher Scientific (Pico Plus 34580 or Femto 34095) or from Li-COR Biosciences (926–95000). Protein band intensity was visualized and quantified in the linear range using LI-COR C-Digit (CDG-001313), Image Studio Software (Version 5.2.5), or ImageJ. For normalization, signals were normalized by the corresponding Ponceau (loading control) stain densitometry intensity in ImageJ.

### Toluidine Blue Staining

Animals were anesthetized with ketamine/xylazine (25 mg/ml / 2.5 mg/ml in PBS) and perfused trans-cardially with ice-cold PBS for 1 min, followed by ice-cold 2% glutaraldehyde, 2% PFA/PBS, pH 7.4 (Electron Microscopy Sciences, #16536-06) for 10 min. Sciatic nerve trunks of naïve and 49 dpc WT and *Hif1a* cKO mice were dissected and post-fixed in perfusion solution overnight at 4°C, followed by embedding in a plastic resin. From sciatic nerve injured mice, nerves segments located 3 mm distal to the crush site were harvested and subjected to epoxy embedding(*75, 76*). Semi-thin axial sections were cut at 0.5 µm thickness and stained with 1% toluidine blue solution. To determine fiber diameter, axon diameter, myelination, and g-ratio, in-house developed quantification program was utilized.

### Primary DRG Neuron Cultures

Lumbar dorsal root ganglia (L3–L5) were harvested from adult WT and *Hif1a* cKO mice, enzymatically dissociated, and plated on 12 mm glass coverslips coated with polyD-lysine and laminin in 24-well plates at a density of one ganglion per well, as described(*15*). Neurons were cultured for 24 h in DMEM/F-12 supplemented with 1× N1 supplement and 10% horse serum. Cultures were fixed in 4% paraformaldehyde for 30 min, rinsed, and immunostained with chicken anti-neurofilament 200 (1:1000) at 4 degrees overnight. For each biological replicate, 25 neurons were imaged in each of three wells, yielding 75 neurons per replicate per genotype. The longest neurite of each neuron was measured using NeuronJ in Image J, by an investigator blinded to genotype.

### Behavioral Assays: Rotarod, inverted wiring hang test, and von Frey test

The rotarod test was used to assess motor coordination and balance. Prior to testing, mice were acclimated to the behavioral testing environment and to the handler by bringing their home cage into the testing room at least 1h before the start of the assay to minimize stress. For training, mice were placed in individual lanes of the rotarod apparatus (DSI-Harvard Biosciences Inc., model 760770) with the rod rotating at a constant speed of 5 rpm. Mice were trained to walk to maintain balance for a duration of 60 seconds. If a mouse fell before reaching 60 sec, the training trial was repeated, but the total number of training attempts per session did not exceed four. Each mice underwent three successful training sessions, with a 5-minute interval between trainings. The apparatus was cleaned with 70% ethanol between trials. On the day of testing, mice were placed in individual lanes on the rotarod, which was programmed to accelerate from 4-40 rpm over 300 sec. Each trial began with the onset of acceleration and ended when the mouse fell from the rod. If a mouse clung to the rod and completed a full passive rotation (i.e., rotated without actively walking), time recording was stopped. Mice that passively rotated or fell within the first 3 sec were given a repeat trial. If a mouse turned around on the rod, the trial was repeated after a 10 min rest period. The apparatus was cleaned with 70% ethanol between each trial. All sessions were recorded on video for subsequent analysis. Behavioral testing was conducted longitudinally, starting pre-injury and then weekly for a total of 8 weeks following bilateral sciatic nerve crush injury. The time to fall was monitored.

For assessment of grip strength, we used an inverted wire hanging test. Mice were acclimated in the mesh for two sessions before the test, spaced two days apart. In each session, the mesh was inverted, leaving the animal hanging by the paws until it dropped 3 times. After acclimation, test was run as follows: three inversions for each mouse, spaced by a 5 min resting time. The average of the three times was recorded as latency to fall.

Mechanical paw withdrawal thresholds were assessed using the up-down method(*77*). Mice were placed individually in transparent acrylic chambers situated on an elevated wire mesh platform and allowed to habituate to the environment for approximately 30 minutes each session in three different days. During the first two sessions of acclimation, animals were left undisturbed. On the last session, a mock test was performed. Following acclimation, animals were tested as follows. Mechanical stimuli were applied sequentially to the mid-plantar surface of the hindpaw using a calibrated series of von Frey monofilaments (ranging from 0.16 g to 2.0 g). Testing initiated with a lower filament of (0.16 g). Each filament was applied perpendicularly to the plantar surface with sufficient force to cause slight buckling and maintained for 3–5 seconds. A positive response was recorded if the mouse exhibited brisk paw withdrawal, shaking, or licking upon or immediately after filament application. In the case of a positive response, the next lower force filament was applied; conversely, a negative response prompted the use of the next higher force filament. Following the first change in response direction (crossover), four additional consecutive stimuli were recorded. The paw withdrawal threshold was calculated using the logarithmic formula described previously (*78*). All experiments were conducted by an investigator blinded to the experimental groups.

### Seahorse Assay

BMDMs ∼50,000 cells were seeded in Xfe96/XF Pro Cell Culture Microplates (103794-100, Agilent) 24 hours before the assay. Cells were treated with vehicle or LPS for 48 hours prior to the start of the assay. The XF96 FluxPak Sensor Cartridge (102416-100, Agilent) was hydrated by adding 200 μL/well of XF Calibrant solution (100840-000, Agilent) the day prior to the assay for a 24 hr incubation in a CO_2_-free incubator at 37°C. The following day, 1 hr prior to running the assay, 100 µL of media was removed, and the cells were rinsed three times with 100 μL/well of assay medium (XF DMEM Base Medium (103575-100, Agilent), containing 10 mM glucose (103577-100, Agilent); 1mM pyruvate (103578-100, Agilent), and 2 mM glutamine (103579, Agilent). After rinsing, assay wells were returned to a final volume of 180 μL/well and left to incubate at 37°C in a CO_2_-free incubator until starting the analysis. For Glycolytic Rate Assays (*79, 80*), Rotenone/Antimycin and 2-Deoxy-D-glucose (103344, Agilent) were re-constituted in assay medium such that final well concentrations were 0.5 μM and 50 mM respectively. For Mito Stress Tests (*80, 81*), Oligomycin and Rotenone/Antimycin (103015-100, Agilent) were re-constituted in assay medium such that final well concentrations were 2 μM and 0.5 μM respectively. Trifluoromethoxy carbonylcyanide phenylhydrazone (15218, Cayman) was reconstituted to the range of doses indicated to optimize for maximal uncoupling of each treatment condition. All assays were conducted on a XFe96 Extracellular Flux Analyzer (S7800B, Agilent) and PER was calculated using Wave 2.6.3 software (Agilent). Following the assay, PER was normalized to cell number with the CyQUANT NF Cell Proliferation Assay (C7026, Invitrogen) according to manufacturer’s instructions.

### Metabolomics

#### Metabolomics sample preparation

BMDMs were cultured as per previously described BMDM culture assay. For metabolomics analysis of cell pellets and media supernatants, bone marrow derived macrophages were plated in 6-well plates at a density of 2 million cells per well in bone marrow media. An extra well of each condition was prepared in parallel for protein quantification. Culturing was conducted as per the BMDM culture protocol mentioned previously. BMDMs were then challenged with LPS or vehicle for 48 hours.

After 48 hours of incubation, media supernatants and pellets were collected for metabolite extraction. To measure metabolites in media supernatants, 1 mL of culture media was collected from each well, transferred to a tube, and spun at 200 g for 4 minutes at 4°C. From the cell-free supernatant, 200 µL was transferred to a fresh tube followed by the addition of 800 µL of ice-cold methanol. For cell-pellet metabolite extraction, the leftover media was aspirated, and 1 mL of ice-cold methanol/water (1:4, v/v) was added to each well, followed by 10-minutes of incubation on dry ice. Cell lysates were then collected into tubes and centrifuged at 12,000 g. For each condition, the volume of supernatant from cell lysates collected for drying was normalized based on protein content measured from the corresponding parallel plate. SpeedVac Vacuum Concentrator (model SPD1030) was used for drying samples.

#### Targeted Metabolomics

Dried extracts were reconstituted in methanol/water (1:1, v/v) and analyzed by LC-MS following a previously published protocol(*80*). Data were processed using Agilent MassHunter Workstation Quantitative Analysis for QQQ (version 10.1, build 10.1.733.0). Heatmaps were post curve analysis conducted via MetaboAnalyst 6.0(*82*).

### Flow Cytometry

Single-cell suspensions from sciatic nerves were prepared as previously described(*16*). Briefly, mice were perfused transcardially with ice-cold PBS, nerves harvested and microdissected into injury (∼3 mm) and distal (∼3 mm) segments. Segments from 3-5 mice were pooled per biological replicate to obtain sufficient cells. Nerves were digested in 4 mg/ml collagenase II (Sigma, C6885) and 2 mg/ml dispase (Sigma, D4693) for 45mins, followed by myelin removal using a 30% percoll gradient (Sigma, #P4937). The resulting single-cell suspension was stained using an established antibody panel and gating strategy to identify major immune cell populations as described(*15*). Data were collected using a FACSCanto II (BD Biosciences) flow cytometer and analyzed using FlowJo 10.8.1 software.

### Roxadustat Administration *in vivo* and *ex vivo*

For *in vivo* treatment with Roxadustat (FG-4592, MedChemExpress cat no: HY-13426, reconstituted to 25mg/ml in DMSO. Roxadustat working solution was prepared fresh daily by diluting 10% stock solution into corn oil for a final concentration of 2.5 mg/ml. This was administered to mice intraperitoneally at a dose of 50mg/kg/day starting just before SNC and ending at 3 dpc or 6 dpc depending on experimental endpoints.

For BMDM cultures, Roxadustat stock was suspended at 50 µM in DMEM-10 (+Rox, as per vendor recommendation) before addition to BMDMs medium for 48hrs while control BMDMs were treated with equivalent volume of vehicle (DMSO in PBS).

### TUNEL Staining

For in situ cell death detection via TUNEL technology, the Roche kit was used (Roche, Cat. No. 11684795910). In brief, DRGs were serially sectioned at 14 μm thickness at −20°C, using a Leica CM 3050S Cryostat. Sections were mounted onto Superfrost Plus (Fisherbrand, 12-550-15) or Superfrost Plus Gold (Fisherbrand, 15-188-48) microscope slides, air dried overnight and stored at −20°C. Sections were warmed to RT, rinsed twice in 1X PBS for 5 minutes each and permeabilized in 0.3% triton-x-100/PBS for 2 minutes at 4°C. As positive control, slides were treated with DNase1 (Sigma, cat no 10104159001, 2mg/mL) for 15 mins at 37°C in a humidified atmosphere in the dark. Next, 50µL of TUNEL reaction mixture (1:50 Enzyme Solution: Label Solution) was added to the positive control and experimental slides while negative control received 50µL of Label Solution (no Enzyme Solution from the TUNEL KIT added). Slides were incubated for 60 minutes at 37°C in a humidified atmosphere in the dark. Slides were then rinsed thrice in 1X PBS for 5 minutes each and cover slipped.

### Figure Making Software

Figures were prepared by utilizing Adobe Illustrator and BioRender Software.

## Acknowledgements

We thank members of the Giger laboratory and Rajiv Ratan for critical reading of the manuscript. This work was supported by the National Institutes of Health, Ruth Kirschstein Fellowships 1F31NS135919 (H.J.H.), 1F31EY036280 (M.C.F.), 1F31AR083249 (S.N.S), NIDCR-T32DE007057 (L.B.S), NCI-R37CA237421 (C.A.L.), and R01NS141351 (R.J.G.), and the Dr. Miriam and Sheldon G. Adelson Medical Research Foundation (R.M.S. D.H.G., and R.J.G.). We thank Dr. Richard Locksley for *Arg1-YFP* (YARG) reporter mice.

## Author contributions

M.A. and R.J.G. conceived and designed the study. M.A., H.J.H., L.B.S., and M.T. performed mouse colony management, genotyping, and sciatic nerve crush/sham surgeries. M.A., H.J.H., M.T., X.Z., and R.K. performed single-cell RNA-sequencing tissue dissociation and library preparation, and M.A., C.N.J., R.K., and D.H.G. conducted the bioinformatic analysis. M.A. and D.S. performed bulk RNA-sequencing sample preparation for DRG and BMDM samples, and M.A. and C.N.J. performed the bioinformatic analysis. M.A. performed qRT-PCR. M.A., H.J.H., L.B.S., N.L., and M.T. performed sciatic nerve and DRG immunofluorescence staining. M.A., M.T., and S.N.S. performed IENF staining and quantification, and M.A. and M.T. performed NMJ whole-mount staining and quantification. M.A. and E.C. performed and quantified toluidine blue staining and electron microscopy. M.A. performed TUNEL staining. M.A. performed Western blotting. M.A. and D.S. performed BMDM cultures, and N.L. performed primary DRG neuron cultures and M.A. and S.N.S. quantified neurite outgrowth. M.A., H.J.H., and M.T. performed rotarod testing, and L.B.S. performed grip strength and von Frey testing. D.S. performed Seahorse assays. M.A. and D.S. performed metabolomics sample preparation, and D.S. and P.S. performed LC-MS and metabolomics data analysis. M.A. and H.J.H. performed flow cytometry. M.A., H.J.H., D.S., L.B.S., and X.Z. prepared figures. M.A., D.S., H.J.H., L.B.S., N.L., M.T., X.Z., S.N.S., P.S., C.N.J., R.K., D.H.G., C.A.L., and R.J.G. curated and organized the data. M.A., D.S., H.J.H., L.B.S., N.L., M.T., X.Z., S.N.S., P.S., E.C., C.N.J., and R.K. performed formal data analysis and validated the results. R.K., D.H.G., C.A.L., and R.J.G. provided resources and study materials. M.A., D.S. and R.J.G. wrote the original draft of the manuscript, and H.J.H., L.B.S., N.L., X.Z., C.N.J., C.A.L., and R.J.G. reviewed and edited the manuscript. M.A., D.S., H.J.H., L.B.S., N.L., M.T., X.Z., S.N.S., P.S., M.C.F., E.C., and C.N.J. created the visualizations. R.M.S., D.H.G., C.A.L., and R.J.G. supervised the project. C.A.L. and R.J.G. managed and coordinated the project. R.M.S., D.H.G., C.A.L., and R.J.G. acquired funding to support the work.

